# AI-Steered Experimentation Scales Discovery and Design of TCR Mimetic Antibodies

**DOI:** 10.64898/2026.12.04.771381

**Authors:** Andrei Slabodkin, Kerry Dobbs, Xiao-Bing Cui, Alan N. Amin, Mattia G. Gollub, Kristina Gurung, Eli N. Weinstein, Elizabeth B. Wood

## Abstract

Therapeutic protein design is bottlenecked by insufficient data linking sequence to biological activity. Here we report a system to synthesize sequences from a defined distribution at massive scale and then profile their activity using single cell sequencing. The laboratory system is controlled by machine learning algorithms, such that it produces large scale, in-distribution, information-rich training data. We applied it to study TCR-mimicking antibodies (TCRms) that can target cell therapies to intracellular antigens. We mapped interactions between generative model-designed scFv-CARs, expressed on human cells, and peptides presented by human leukocyte antigens (pHLA). A transformer trained only on these data predicted interactions between unseen scFvs and pHLAs, and its performance improved reliably according to a scaling law with increasing data. The model revealed rough, navigable TCRm sequence-activity landscapes. Overall, AI-driven experimentation enabled programmable construction of massive laboratory training datasets, enabling training of foundation models for therapeutics design.

---

AI carries dramatic potential for designing human therapeutics. But models’ current capabilities rest heavily on sparse, heterogenous datasets accumulated over decades.^3;4;7;15^ Building models with new design capabilities requires the ability to construct comprehensive sequence-function maps of new biological territory. In principle, with sufficient scale and control over laboratory feedback, foundation models could even be trained from scratch for emerging therapeutic modalities and targets.

One approach to laboratory feedback is to design, make and test sequences individually. This allows detailed characterization of each sequence’s activity, but is limited in scale. ^53;51^ Much larger scale can be achieved using pooled high-throughput screening technology, such as phage or yeast display, or techniques such as immunization. ^5;60;21;65;20^ But current methods struggle to produce relevant, in-distribution, machine-learning ready data. Screening libraries are typically random rather than designed by a model; the screen’s biological context can differ substantially from the therapeutic context; the measurements are often binary or low-dimensional; negative examples are often missing, blocking effective downstream training.

We develop ViSTA (Variational Synthesis for Targeted data Acquisition), a programmable data generation system for learning large scale sequence-activity maps. ViSTA synthesizes model-designed DNA at very large scale from a defined distribution using variational synthesis. ^61;63^ It then measures activity at high-throughput, using single cell sequencing.^30;40^ ViSTA is lab-in-the-loop: it uses models to steer and control the *in vitro* data generation process, and then to learn from the resulting data while correcting for experimental noise and limitations. We leverage this end-to-end control to create datasets that are large scale, in-distribution, and carry rich information for learning.

We demonstrate ViSTA with an application to immunotherapies, mapping the landscape of interactions between human antibody CDRH3s and intracellular antigens presented as peptides on HLA-A*02:01 (pHLAs). ^29;67;54^ We synthesized and screened ∼163 million designed scFv sequences, spanning human antibody diversity, against 100 DNA-barcoded pHLA targets, recovering ∼13,000 diverse and specific TCR mimics. We used this data to train a transformer capable of predicting unseen scFv-pHLA interactions, achieving a median 115× increase in enrichment over a random predictor on seen pHLA targets, and 69× on unseen pHLAs. The model revealed a sequence-activity landscape that is both rough and navigable, with diverse local maxima, steep activity cliffs, and wide attraction basins. ^48;44;47^

## A programmable large scale data generation system

We aimed to train models that can predict biological activity *y* from amino acid sequence *x*. To ensure models are accurate and useful, we need laboratory data that is large scale, in-distribution, and carries rich biological signal. ViSTA programmably generates data and trains models by (1) synthesizing DNA encoding many sequences *x* drawn from a target distribution, (2) expressing these *x* in human cells and measuring their activity *y* by single cell sequencing, and (3) training probabilistic transformer models that predict *y* from *x* (Figure 1). We detail each step below

**Figure 1:**
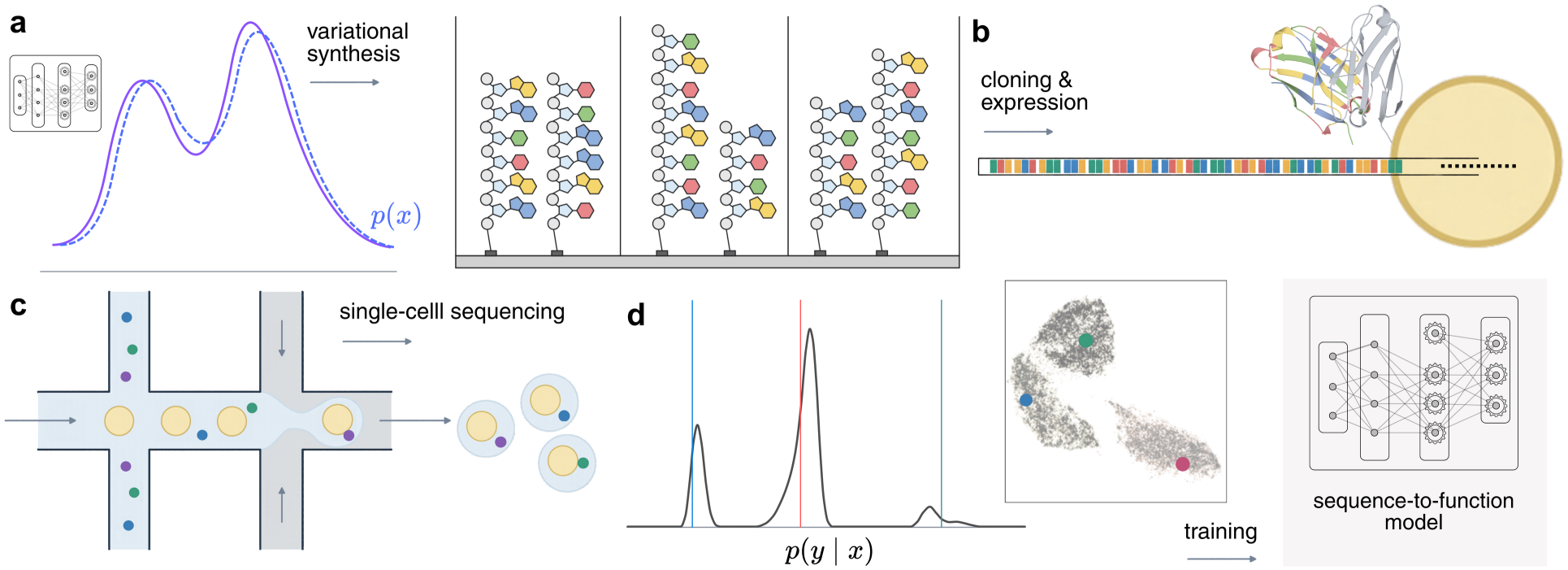
ViSTA programmably generates large scale data for learning sequence-to-function models. **a.** To generate training data, ViSTA first synthesizes large numbers of in-distribution sequences using variational synthesis, which fits a generative model to a target distribution, *p*(*x*), and then uses this generative model to control stochastic oligonucleotide synthesis. **b,c.** To measure biological activity *y*, ViSTA clones and expresses the library in human cells (b), and then recovers sequences *x* and high-dimensional activity measurements *y* by single cell sequencing (c). **d.** To learn to predict activity *y* from sequence *x*, ViSTA trains a large scale transformer model on the data, using a training objective that accounts for the experimental process.

To generate training data, ViSTA first synthesizes oligonucleotides. For a sequence-activity model to generalize to biologically relevant sequences, its training data should include a large number of sequences *x* that are similar to those it will encounter after deployment.^50;9^ ViSTA minimizes the distribution shift between training and deployment by first specifying a target distribution, *p*(*x*), that describes the sequence space of interest for model predictions. Then, it uses variational synthesis to physically make, as DNA, quadrillions of independent designs that closely follow *p*(*x*) (Figure 1a). ^61;63^ Variational synthesis achieves this large scale by first fitting a generative model to data from *p*(*x*) and then using this generative model to control stochastic oligonucleotide synthesis, such that every synthesized molecule of DNA is an independent sample from the model. The objective minimizes distribution shift between the chemically synthesized sequence distribution and the target distribution *p*(*x*), ensuring the sequences we synthesize are in-distribution, and so the sequence-activity model will generalize.

Next, to generate training data, ViSTA measures the sequences’ biological activity. For a sequence-activity model to be biologically relevant, its training data should provide a detailed characterization of activity in a biological context similar to that it will encounter after deployment. That is, there should be minimal shift in *p*(*y* | *x*) between training and deployment.^50;31^ To match a human context, ViSTA assembles the library into a therapeutic construct and expresses it in human cells (Figure 1b). Then, ViSTA recovers the sequences *x* and obtains a high-dimensional measurement of activity *y* by droplet-based single cell sequencing (Figure 1c). A key challenge is that single cell sequencing is limited in scale, which bottlenecks dataset sizes. We employ *LeaVS*: we sort out and sequence only cells that show high overall activity based on a fluorescent marker (FACS), then correct for the unsequenced *x* post-hoc during training, using the variational synthesis model. ^64^ We also employ *LIFT*: we pack multiple *x* into the same cell and droplet, then deconvolve their activity during training. ^36;62^ These techniques are capable of providing nearly as much information as measuring activity *y* for every sequence *x* in every cell.

Finally, ViSTA trains a model on the data (Figure 1d). To learn an accurate sequence-activity predictor, we need an expressive model and a training procedure that accounts for the experiment’s noise and limitations. ViSTA uses a transformer model with a probabilistic loss. ^57^ To model noisy single cell count data, the loss uses a negative binomial.^19;39;59^ To account for the missing *x* sorted out by FACS, we integrate over the variational synthesis distribution; this *LeaVS correction* also serves to deconvolve the activity of different *x* in the same droplet. ^62;64^ In short, we co-design the model training algorithm with the wetlab experiment to maximize information.

Overall, ViSTA provides rich activity measurements at scale. In contrast to conventional high-throughput screening methods such as phage display, ViSTA provides machine learning-ready, in-distribution data, from human therapeutics expressed in human cells, with high-dimensional readouts of biological activity. In contrast to conventional low-throughput assays, ViSTA can test the activity of a hundred million designed sequences in a single pooled experiment.

### Multiplexed measurements of peptide-HLA interactions with human-like scFv CARs

While immunotherapies can be curative, most cancer driver proteins are intracellular and hence hidden from the immune system. They can appear on the cell surface only as short peptide fragments presented in complex with HLA molecules (pHLA/pMHC).^29^ TCR mimicking (TCRm) antibodies can recognize pHLAs, and have shown substantial clinical potential formatted as bispecific T cell engagers, antibody-drug conjugates and chimeric antigen receptor (CAR) T cell therapies (Figure 2a). ^24;54;67^ But discovering and designing therapeutic TCRms has posed a major challenge. ^35;23^ Peptides are in a dynamic complex with the HLA molecule, whose peptide-binding groove presents a flat surface with limited opportunities for high-affinity antibody binding. Both on-target activity and specificity must be high, since expression of pHLAs on tumors can be low, but cross-reactivity with peptides from normal tissue can lead to fatal toxicities ^17^. Screening technologies such as phage display have struggled to find TCRms, even as promising pHLA targets proliferate through more comprehensive tumor sequencing and studies of the dark proteome.^56;49^ We applied ViSTA to map interactions between antibodies and pHLAs in a human therapeutic context.

**Figure 2:**
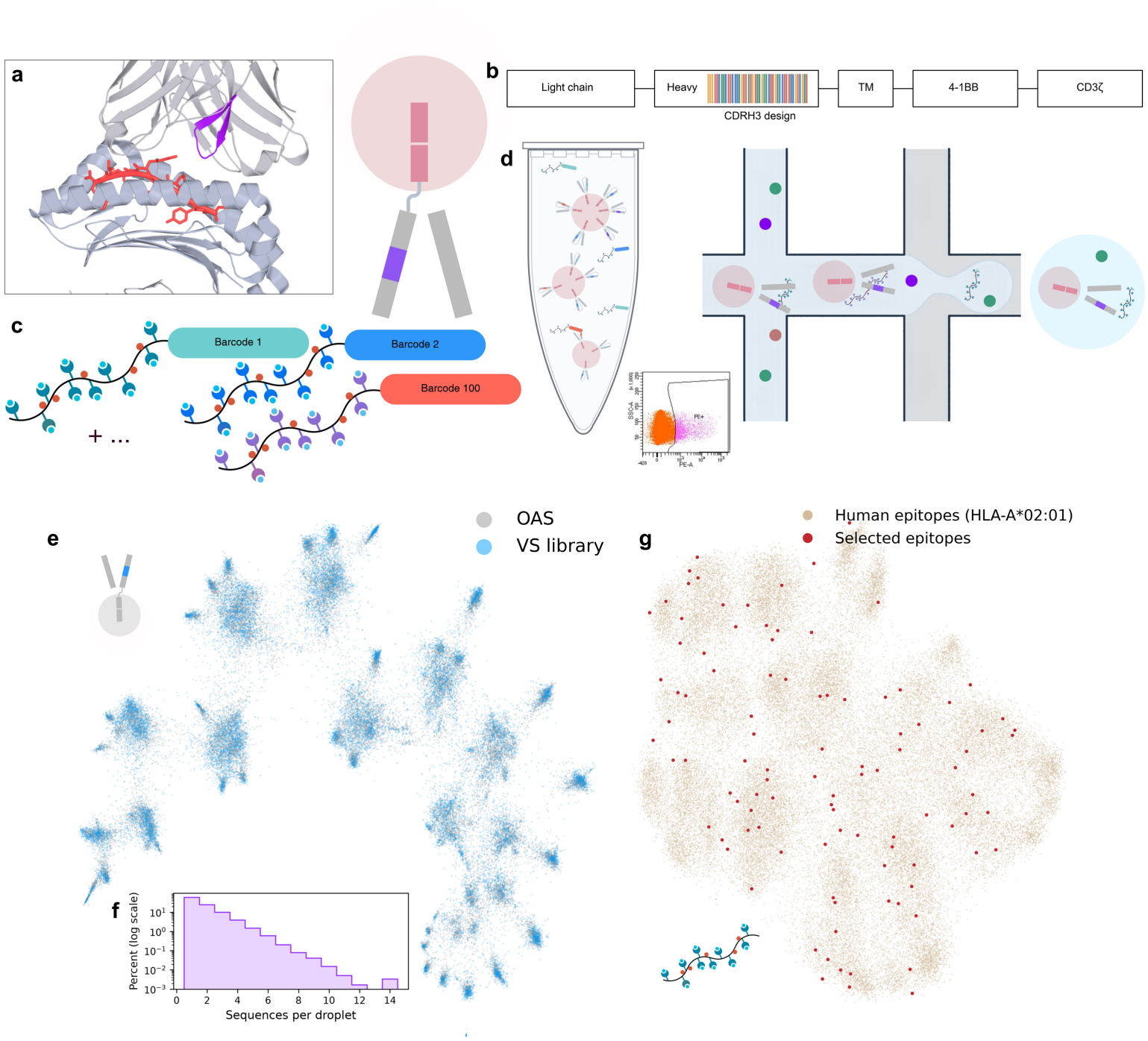
Measuring interactions between human-like scFvs and pHLAs using barcoded dextramers. **a.** We measured interactions between scFv CDRH3s (purple) and peptides presented on an HLA molecule (red). **b.** The synthesized library was assembled into the CDRH3 region of a second generation CAR-scFv construct **c.** We expressed the CAR-scFv on the surface of human HEK cells, and then stained with pHLAs carried by dextramers, multivalent fluorescent polymers carrying both pHLAs and a DNA barcode specific to the peptide sequence. **d.** We sorted out cells with high fluorescence by FACS, and then recovered their scFv sequence and the bound dextramers by droplet-based single cell sequencing. **e.** UMAP showing the overlap between sequences from a database of human antibodies (OAS) and sequences synthesized by variational synthesis. Strong overlap suggests the sequence-activity model will generalize across the human distribution. **f.** Distribution of scFvs per droplet. To increase information in the training data, we allow multiple scFvs per cell and droplet (*LIFT*).^62^ **g.** UMAP showing the overlap between the human HLA-A*02:01 peptidome, and the peptides selected for the screen. The peptides were selected by sequence kernel thinning to ensure they are representative of the entire peptidome distribution.

First, we specified the target sequence distribution and synthesized samples. Our goal was to build a sequence-activity model that makes reliable predictions about safe and developable human-like antibody sequences. We therefore chose as our target *p*(*x*) the distribution of human antibody sequences found in individuals without autoimmune disorders. We previously trained a generative variational synthesis model on ∼320 million post-selection human antibody CDRH3 sequences collected by repertoire sequencing. ^63^ The data was from the Observed Antibody Space and curated to exclude individuals with annotated autoimmune conditions or related disorders. ^46^ We then synthesized ∼10^16^ samples from the generative model using the learned stochastic synthesis protocol, as described in Weinstein et al. ^63^. Sequencing confirmed a close match between the distribution of synthesized sequences and held-out human CDRH3s (Figure 2e). By comparison, a conventional high diversity library showed large distribution shift.^63^

Next, we obtained high-dimensional activity measurements. We assembled the CDRH3 oligonucleotides into a second generation CAR-scFv backbone and delivered the library via lentivirus into human HEK cells (Figure 2b). We set the viral titer to achieve a multiplicity of infection above one (Figure 2f). To measure scFv-pHLA interactions, we applied a library of dextramers, multivalent fluorescent and DNA-barcoded polymers carrying selected pHLAs (Figure 2c).

To optimize our model’s generalization across the space of HLA-A*02:01-presented peptides, we algorithmically controlled the distribution of pHLAs to match the HLA-A*02:01 peptidome. First, to model the peptidome, we collected all human proteome-derived peptides predicted to be presented by NetMHCpan. ^52^ Then, we selected a set of 100 representative pHLA targets from a catalog of previously manufactured dextramers (Figure 2g). We prioritized pHLAs by minimizing the maximum mean discrepancy between the chosen set and the predicted peptidome, using a kernel that is characteristic for biological sequences, meaning it is sensitive to arbitrary distribution mismatch. This *sequence kernel thinning* approach extends kernel thinning and sequential Bayesian quadrature to biological sequences (Section A). ^1;25;12^ We observed a strong distribution match between our selected targets and the the HLA-A*02:01 peptidome, as compared to random samples from the catalog (Figure 7a). The peptides were diverse, with a minimum sequence distance of 4 (Figure 7b).

We sorted the dextramer-stained cells by fluorescence using FACS, enriching for cells with high binding against one or more pHLA targets (Figure 2d). Finally, we performed droplet-based single cell sequencing, to recover both (1) the scFv CDRH3 sequence(s) in each droplet and (2) a vector of counts describing of the number of bound dextramers containing each pHLA target. The number of dextramer counts provides a relative measure of binding strength. ^11^ In sum, we collected large scale data connecting scFv sequences to a high-dimensional measurement of their on-target and off-target pHLA binding, in a human therapeutic context.

### A dataset of scFv-pHLA interactions

We applied ViSTA to collect MESA (Massive set of Epitope-Specific Antibodies), a large scale dataset of scFv-pHLA interactions. In two batched experiments, we stained ∼143,500,000 cells containing ∼163,590,000 designed scFv sequences against the 100 pHLA dextramers, and sequenced 59,597 droplets containing 100,055 total scFvs sequences.

Examining the pattern of raw dextramer counts across pHLA targets within each droplet, we observed diverse scFv specificities (Figure 3a). One major cluster of 4,613 droplets (7.7%) showed broad binding across nearly all pHLA targets, implying these scFv are not peptide specific, but rather bind HLA-A*02:01 or components of the dextramer. These droplets still showed zero binding for two pHLA targets; follow-up by the manufacturer confirmed this was because dextramer synthesis failed. The remainder of the droplets (92.3%) showed sparser binding patterns indicative of some peptide specificity, with 13,268 droplets (22.2%) showing strong specific binding against just one pHLA (defined as on-target dextramer counts ≥ 20 and ≥ 20× higher than the maximum off-target).

**Figure 3:**
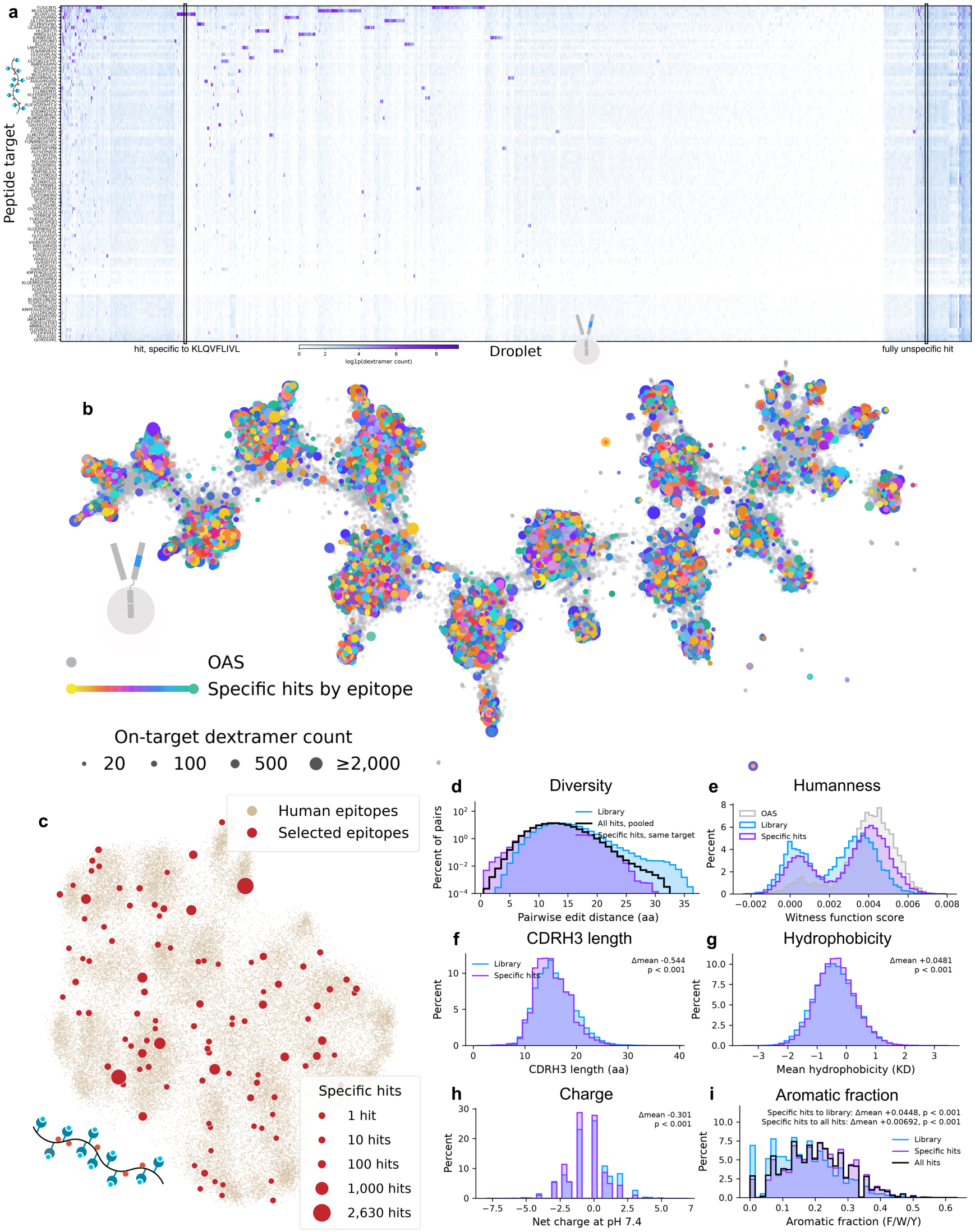
MESA: a large scale dataset of scFv-pHLA interactions. **a.** Dextramer counts for sequenced droplets (columns) and pHLA (rows). Droplets are clustered and down-sampled to fit on the page and show general patterns. **b.** Low-dimensional representation (UMAP) of receptor sequences: human antibodies (OAS) and specific hits, colored by the pHLA the hit is specific to, and sized by the on-target dextramer count. **c.** UMAP of peptides: human epitopes (HLA-A*02:01) and selected peptides, sized by the number of specific hits found against each. **d.** Pairwise edit distance (Levenshtein) between sequences in the initial library, between sequenced scFvs (all hits), and between hits specific to the same pHLA target. **e.** MMD witness function score evaluating how similar sequences are to human sequences versus the synthesized library. We compare actual human sequences (OAS) to library sequences and sequences collected from the screen (hits). **f–i.** Comparing scFv library sequences and specific hits: CDRH3 length (f), hydrophobicity (g), net charge at pH 7.4 (h), fraction of aromatic residues (i). P-values are from the Mann Whitney U test.

We find scFvs that target diverse pHLAs (Figure 3b). 86 out of 98 synthesized pHLAs (88%) are hit by at least one specific scFv. These pHLAs are found spread throughout the HLA-A*02:01 peptidome (Figure 3c). The median number of specific droplets per pHLA is 25, and the maximum 2,630. So while specific scFvs are rare, the HLA-A*02:01 peptidome can still be broadly targeted by humanlike antibodies, underlining the promise of TCRms as a therapeutic class.

The scFvs we found were diverse, even among those that targeted the same pHLA. There were a median of 12 amino acid differences between any two pHLA-specific scFvs (Figure 3d). Qualitatively, in a low-dimensional sequence embedding, scFvs that target the same pHLA are found across the distribution of human antibodies (Figure 3b). These scFvs also vary widely in the number of dextramer counts against each target, suggesting diverse affinity levels. So unlike many immunization campaigns, the antibodies we find are not dominated by one or a few clonal families.

We next evaluated whether these pHLA-specific scFvs resemble human antibodies. To obtain a stringent overall measure of humanness, we focus specifically on the residual mismatch between the variational synthesis library and the human antibody distribution. We use the *witness function* of the maximum mean discrepancy to score how closely an individual sequence matches the human distribution as compared to the library.^37;63^ The distribution of witness function scores for pHLA-specific scFvs closely overlap the distribution of scores for held-out human antibodies (Figure 3e). Indeed, the distribution of hits is more human-like than the variational synthesis library, suggesting the screen is selecting for human-like sequences. Overall, the results confirmed that ViSTA produces in-distribution training data.

We next examined biophysical and physicochemical features that might distinguish pHLA-specific scFvs. Compared to the variational synthesis library, pHLA-specific scFvs show little difference in CDRH3 length, hydrophobicity or charge (Figure 3f-h). We noted a modest enrichment for aromatic amino acids among pHLA-specific scFvs (Figure 3i), a feature that has been associated with polyreactive or “sticky” antibodies. ^32^ To investigate whether this relationship held in our data, we compared pHLA-specific scFvs to all sequenced scFvs, and found similar enrichment, suggesting that among human-like scFvs, more aromaticity does not inevitable result in higher TCRm polyreactivity (Figure 3h). We further examined physicochemical features among the subpopulations of scFvs that were specific to individual pHLA targets, and found similar results to the overall population (Figure 9, Figure 10, Figure 11, Figure 12). In sum, we did not observe simple physicochemical rules to distinguish TCRms from other human-like scFvs, motivating the development of machine learning models.

### A transformer model of scFv-pHLA interactions

We used the MESA dataset to learn to predict scFv-pHLA interactions from sequence. We trained a transformer model, using a probabilistic training objective that accounts for the experimental design.

The model was designed to predict binding strength given the scFv’s CDRH3 amino acid sequence and the pHLA’s peptide amino acid sequence (Figure 4a). Each sequence was separately encoded, using a foundation model trained on evolutionary sequences and structure, ESM-2^34^. These encodings were then passed through transformer blocks to obtain sequence representations. ^58^ The representations were combined with a bilinear layer to model interactions, and then a final linear layer predicts binding strength.

**Figure 4:**
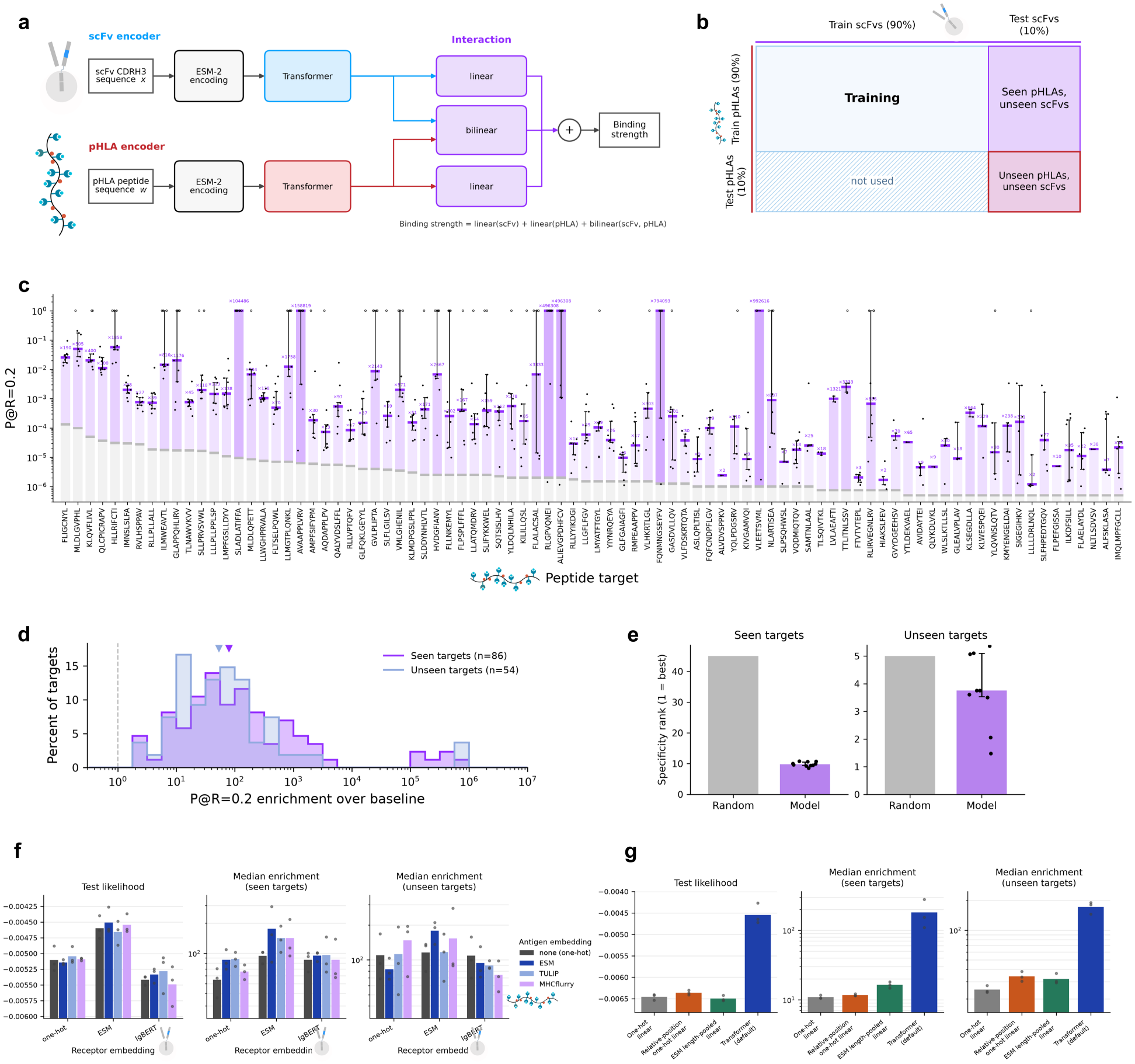
A transformer model of scFv-pHLA interactions. **a.** Model architecture. **b.** Train/test split of the scFv × pHLA matrix. **c.** The model’s estimated precision at recall at least 0.2 when predicting scFvs specific to each seen pHLA target (purple), compared to that of a random predictor based on the baseline hit rate (gray). The expected hit enrichment from the model is the factor increase. Dots show individual cross-validation folds; the purple line is the median over folds and the whiskers show the 25th and 75th percentiles. Performance estimates correct for unsequenced cells using 2000000 library samples. ^64^ **d.** Distribution of the enrichment across all unseen pHLA targets, compared to seen targets. **e.** Specificity rank of the model, i.e. the rank assigned to the true pHLA target, compared to a baseline random prediction based on each pHLA’s effective concentration. Dots show variation across cross validation fold; the bar is the median and whiskers whiskers show the 25th and 75th percentiles. Left: rank within pHLA targets seen during training; rank within pHLA targets not seen during trainnig. **f.** Test likelihood and median enrichment (seen and unseen targets) for receptor different ways to embed the receptor sequence (one-hot, ESM, IgBERT) and the antigen sequence (one-hot, ESM, TULIP, MHCflurry). **g.** Comparison to linear models: test likelihood and median enrichment (seen and unseen targets) for linear models (one-hot, relative-position one-hot, ESM length-pooled) and our transformer-based model. In (f,g), dots show performance across three training runs on the same data with different seeds, and bars show the average.

To train the interaction model on droplet sequencing data, we first pooled the model’s predictions across each scFv sequence to form a droplet-level prediction of binding.^62^ We multiplied by an estimate of the effective concentration of each pHLA target, based on the average dextramer counts of each pHLA target in non-specific droplets, to place different targets on the same scale. We modeled the single cell counts with negative binomial noise.^59^ In addition to modeling the droplet data, it is also critical to correct for the unsequenced low-activity cells that were sorted out. We added a LeaVS correction term to the training objective that adjusts for these missing negative examples. ^64^ First, we calibrated our FACS fluorescence data to the single cell sequencing data, to estimate a histogram of the total dextramer counts across all 140 million initial cells (Figure 8). Then, we computed the likelihood of this distribution by integrating over the variational synthesis model, using an adaptive importance sampling strategy (Section C). Intuitively, this approach works by generating challenging negative examples from the variational synthesis model. It both corrects for missing data and deconvolutes droplets with multiple scFvs. ^62^

We trained and evaluated models using ten-fold cross-validation. In each split, we held out a subset of droplets and a subset of pHLA targets, enabling evaluation of generalization to unseen pHLAs as well as unseen scFvs (Figure 4b). The splits avoided any sequence overlap between the train and test sets (Figure 14). We initialized models using *µ*P; we trained by subsampling minibatches of droplets and optimizing with Adam; we early stopped based on the validation loss. ^66;28^

We first evaluated the model’s ability to predict interactions between unseen scFvs, held-out of training, and seen pHLA targets, observed during training. We estimated the model’s precision and recall recovering scFvs specific to each pHLA target, from among scFvs in the initial library. To account for unsequenced cells, the performance estimate combined held-out droplets with samples from the library distribution, according to LeaVS. ^64^ We quantified the model’s ability to enrich for pHLA-specific scFvs, by computing the increase in precision over a random predictor, at a recall at least 0.2. Estimated performance varies across pHLAs, with a median 115x enrichment across targets, a minimum of 2.4x and maximum *>*10,000x (on average across cross validation folds; Figure 4c). So, the model can predict unseen, pHLA-specific scFvs. Performance differences across targets were only modestly related to differences in the amount of training data per target (Spearman’s *ρ* of 0.4 between the specific hit rate of a pHLA and its median enrichment across folds), suggesting some scFv-pHLA interactions are intrinsically easier or harder to learn. We further investigated the model’s understanding of peptide specificity, which is critical for avoiding off-target interaction. Given a pHLA-specific scFv, we asked how well the model can predict which pHLA it is specific for, by calculating the rank the model assigns to the true target as compared to all other targets seen during training. We compared to a naive baseline that ranks targets based just on hit rate. Across all pHLA targets and folds, the median specificity rank of the true target is 10, whereas the naive baseline ranks it 33 (mean across cross-validation folds; Figure 4e). Overall, these results show the model is capable of predicting scFv-pHLA interactions, for sequences drawn from the distribution of human-like antibody CDRH3s

Next, we evaluated the model’s ability to generalize to unseen pHLA targets, predicting interactions between scFvs and held-out pHLAs. Since the target pHLAs were chosen to be maximally diverse by sequence kernel thinning, these unseen pHLA targets are distant, with Levenshtein distance of 4 or more to the closest seen target (Figure 7b). We found the model was capable of enriching for scFvs that are specific against unseen pHLAs, achieving a median enrichment of 69x across targets (mean across cross-validation folds; Figure 4d). The model could also weakly distinguish which pHLA the scFv is specific to, among unseen pHLAs (Figure 4e). Overall, then, the model is capable of generalization across the HLA-A*02:01 peptidome.

We evaluated the contribution of the model’s components. Using an antibody-specific language model to encode the scFv, IgBERT, rather than ESM, produced a modest drop in performance, measured by held-out likelihood and by enrichment for seen and unseen pHLAs (Figure 4f).^27^ Using one-hot encoding similarly decreased performance. Using a pHLA-specific model to encode the pHLA, MHCflurry, or a TCR-pHLA-specific model, TULIP, led to slightly worse performance, as did using a one-hot encoding (Figure 4f).^45;43^ Using a linear model instead of a transformer led to a substantial drop in performance, even when the linear model used representations from ESM (Figure 4g). The model’s performance was robust to hyperparameters of the training algorithm, including the batch size, the learning rate, the early stopping metric, and the hyperparameters of the Adam optimizer (Figures 22 to 24).

### The landscape of scFv-pHLA interactions

The transformer model provided an estimate of the landscape of scFv-pHLA interactions, across human CDRH3s and the HLA-A*02:01 peptidome. We sought to characterize the landscape’s features and geometry, and its implications for scFv design. Is the landscape smooth or convex? Is it tractable to optimize scFvs?

We first examined the local smoothness of the sequence-activity landscape. We computed an *in silico* deep mutational scan of a sequence, by evaluating how the model’s prediction of binding counts changes when we modify individual amino acids (Figure 5a). ^14^ We focused on top 20 targets by the number of specific hits, and a single cross-validation fold. We found that while most single amino acid changes had little effect, some could be dramatic, ablating activity entirely (Figure 5b). For observed pHLA-specific scFvs, single mutations were predicted to change interaction strength by by a factor of 0.24-1.6x (10th-90th percentile), with an average of 0.7x, meaning mutations reduce interactions on average. In random samples from the scFv library, single mutations were more neutral, changing interaction strength by 0.56-1.64x with an average of 0.97.

**Figure 5:**
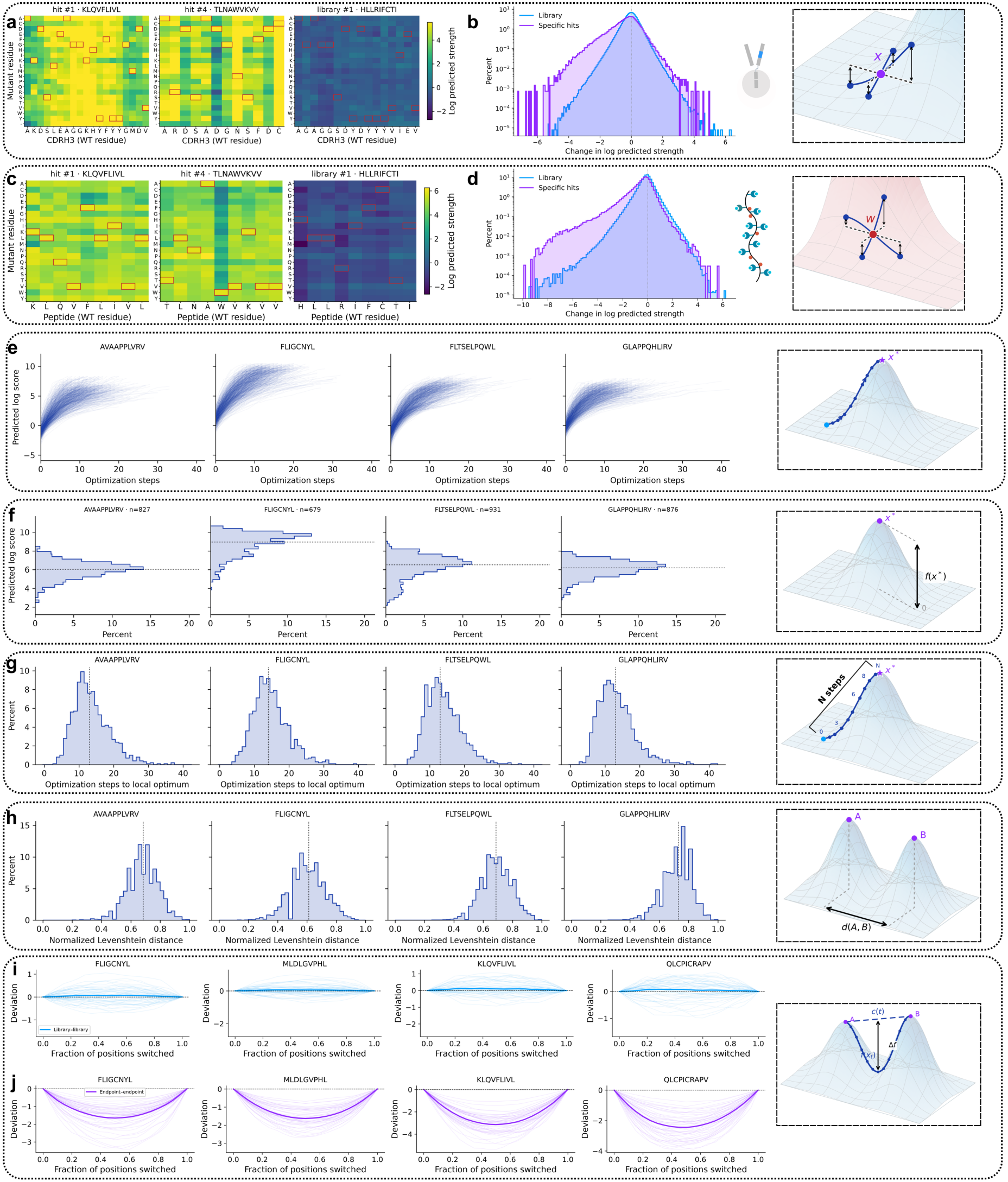
Features of the TCRm sequence-activity landscape. We performed *in silico* deep mutational scans for scFv-pHLA pairs, evaluating the model’s prediction of expected dextramer counts as a measure of interaction strength. In (a) and (b), we mutate the scFv CDRH3. In (c) and (d), we mutate the peptide. **a.** Absolute change in the model prediction for three scFv-pHLA pairs. Two of the scFvs are hits specific to the pHLA (left), the third is a random library scFv sequence. **b.** Distribution of the change in log predicted strength for single CDRH3 mutations, for library sequence and pHLA-specific hits. **c-d.** Same as (a) and (b) but mutating the peptide instead of the CDRH3. **e.** Interaction strength along 1,000 greedy scFv optimization trajectories, for four pHLA targets. **f.** Height of the local optima. **g.** Number of optimization steps (mutations) to the local optimum. **h.** Normalized Levenshtein edit distance between local optima. **i.** Deviations from convexity: predicted score minus the endpoint chord, along sampled paths between pairs of library sequences (50 random pairs, 16 random paths per pair; solid line shows the average). **j.** Same as (i) but along paths between local optima.

We next examined more global features of the sequence-activity landscape. We ran *in silico* scFv optimization campaigns, starting from random library sequences and then, at each step, greedily choosing the single mutation that increased interaction strength with a pHLA target the most (Figure 5e, , Figure 15). We halted optimization at local optima, when no single mutation could increase interaction strength, or at 40 steps (0.015% of trajectories). Greedy optimization reliably found scFvs with high interaction strength against different pHLA targets (Figure 5f, Figure 16). We found many local optima, regardless of the pHLA target: across 1000 random initial scFvs, most optimization trajectories ended up in different local optima, and few local optima were reached by more than one initial scFv (Figure 17). The attraction basins were wide: starting points often took over 15 mutations to reach a local optimum (Figure 5g, , Figure 18). The local optima themselves were diverse, with typical pairwise sequence similarity (Levenshtein) of 30-40% (Figure 5h, Figure 19).

Since the landscape showed multiple local maxima, we sought to measure the extent of non-convexity.^33^ We examined mutational paths between scFv sequences, that convert one sequence into the other by switching amino acids one at a time. At each point along the path, we measured the difference between the sequence’s interaction strength and the value predicted by a weighted average of the two endpoints, i.e. *f* (*z_t_*) − ((1 − *t*)*f* (*x*) + *tf* (*y*)), where *z_t_* is a point along the path between *x* and *y* at which a fraction *t* of positions have changed. We found maximizing scFv-pHLA interaction is a highly non-convex optimization problem: negative values are common not only on paths between local maxima, but also on paths between random library sequences (Figure 5ij, , Figure 20, Figure 21). The extent of convexity violation varies among different mutational paths. Nonetheless, most points along most paths between local optima retained at least some activity, implying a “ridge” connecting the landscape’s peaks.

In sum, the TCRm sequence-activity landscape defied classical optimization assumptions: small changes in sequence produced large changes in activity; local optima were abundant; surfaces were often non-convex. At the same time, optimization remained possible: greedy optimization often led, after many mutational steps, to high interaction strength.

### A transformer scaling law from laboratory data

We next sought to understand how model performance scaled with increasing data. Ideally, a data generation system should deliver reliable returns, with more data producing steadily better model performance. Such *scaling laws* have been found for transformer models of language and vision, trained on data scraped from the internet. ^26;22^ But scaling laws are not inevitable. For example, improvement can halt or flatten out if data runs out, or if there is no more signal the model can extract. We sought to understand whether our combined laboratory data generation and learning system could deliver a reliable scaling law, as we measured the activity of more sequences from the variational synthesis library. We trained the transformer model on subsets of the MESA dataset, of increasing size, and evaluated performance with 10-fold cross-validation (Figure 6a)

**Figure 6:**
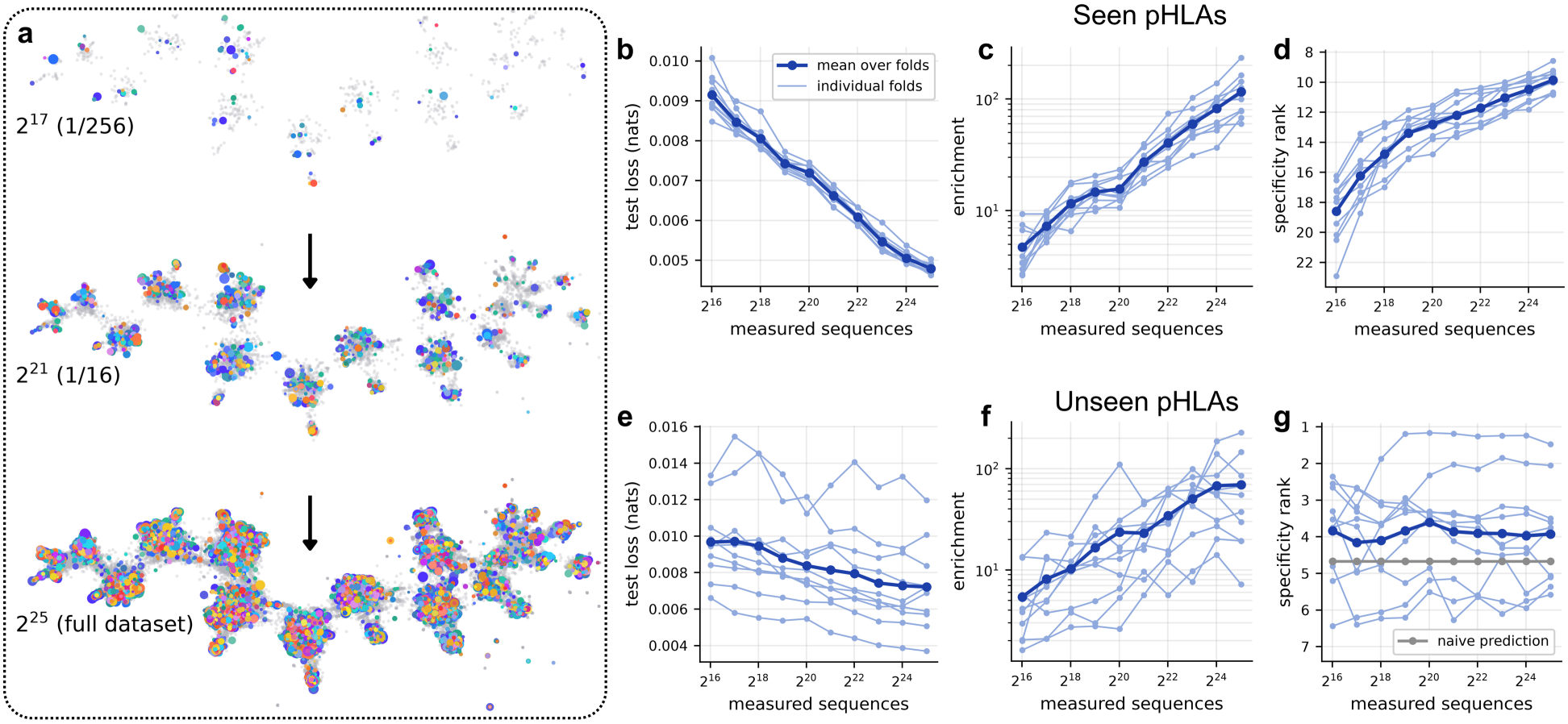
A transformer scaling law from laboratory data. Model performance predictably increased with increasing dataset size. **a.** UMAP of receptor sequences with specific hits at 2^17^, 2^21^ and 2^25^ measured sequences. **b–d.** Performance at predicting interactions with seen pHLA targets: test loss (a), enrichment (b), and specificity rank (c) versus number of measured sequences; thin lines are individual cross validation folds, bold line is the mean. **e–g.** Same quantities, for predicting interactions with unseen pHLAs; the grey line in f shows the naive baseline prediction.

We found smooth scaling of the model’s test loss (Figure 6b). At an effective screen size of 2^15^ sequences, we begin to see hits. As the screen size increased, the test loss–the negative log likelihood of the test set–decreased steadily according to a power law, over several orders of magnitude. This scaling law is characteristic of transformers applied to other domains, such as text and images ^26;22^. By contrast, when we replaced the transformer with a linear model, performance saturated and the scaling law failed (Figure 25).

As data increased, we also observed reliable improvements in the model’s performance on downstream tasks. We first examined tasks involving pHLAs seen during training. The model became steadily better at predicting which scFvs interact specifically with a pHLA, and better at predicting which seen peptide they are specific to (Figure 6cd). We next evaluated generalization to unseen pHLAs, held out of training. Still, the model became steadily better at enriching for pHLA-specific scFvs (Figure 6ef). However, the model did not similarly improve at distinguishing which pHLA an scFv is specific to among unseen pHLAs (Figure 6g). This suggests that while the model has learned general rules about which scFvs are more likely to interact with an HLA-presented peptide, the specificity rules are still poorly understood for unseen peptide sequences. A better understanding of peptide specificity will likely require scaling up the number of pHLAs that are tested, not just the number of scFvs.

Overall, these results showed that ViSTA’s combination of laboratory data generation and training algorithm led to a reliable scaling law. So scaling laws for biological machine learning can be produced *de novo* with data generated in the laboratory, under the right mix of experiments, models, and learning systems.

## Discussion

We demonstrated the programmable construction of a large scale training corpus for biological machine learning. ViSTA uses generative models to control large scale library design and synthesis, and single cell sequencing to read out a high-dimensional measure of activity. We applied ViSTA to an outstanding therapeutic challenge where existing data are highly limited, TCRm design. We discovered thousands of TCRms among the generative model’s designs, and trained a transformer capable of predicting interactions between human-like scFvs and pHLAs in a human context.

Our models revealed sequence-activity landscapes that were “rough but navigable”: they simultaneously violate standard smoothness and convexity assumptions, and allow tractable optimization over long trajectories. ^48;47^ This finding held across different pHLA targets. Other recent studies have also found rough-but-navigable landscapes, in other biological contexts.^48;44;55^ Such landscapes may be common, underlining the importance of large scale data collection, expressive models, and efficient learning systems.

ViSTA bridges advances in generative molecular design and single cell measurement, linking therapeutic interventions to biological effects at scale. Looking forward, the path is towards deeper and broader understanding of the biological effects of molecular interventions. One direction is to expand the molecular design space, using variational synthesis to explore other designed distributions of proteins, RNA or DNA. ^63;2^ Another direction is to apply the multimodal toolkit of single cell technologies, to characterize cell state and obtain richer measurements of biological function. ^13;10;42^

## Acknowledgments

We wish to thank Benjamin Umans and Gavin Thurston for helpful discussion and feedback, as well as the University of Massachusetts Genomics Core, Immudex ApS and Google for Startups.

## A pHLA Library Design

We aimed to learn as much as possible about peptides presented on human HLA-A*02:01. We define *p*(*w*)as the distribution of human peptides and selected a subset that approximated it as accurately as possible using active learning techniques. In detail, we collected all protein sequences from the reference human proteome for which an expression of at least 0.5TPM (transcripts per million) was detected in at least one tissue type according to the GTEx database (^38^). We then used NetMHCpan-4.1 to select the epitopes subset with weak or strong predicted presentation on HLA-A*02:01. Lastly, we used sequential Bayesian quadrature (SBQ) with a Hamming IMQ kernel to select sequences from among a set of commercially available dextramers that best approximate *p*(*w*)^25;1;12^. This provides points that minimize posterior variance of models trained on the data.

**Figure 7:**
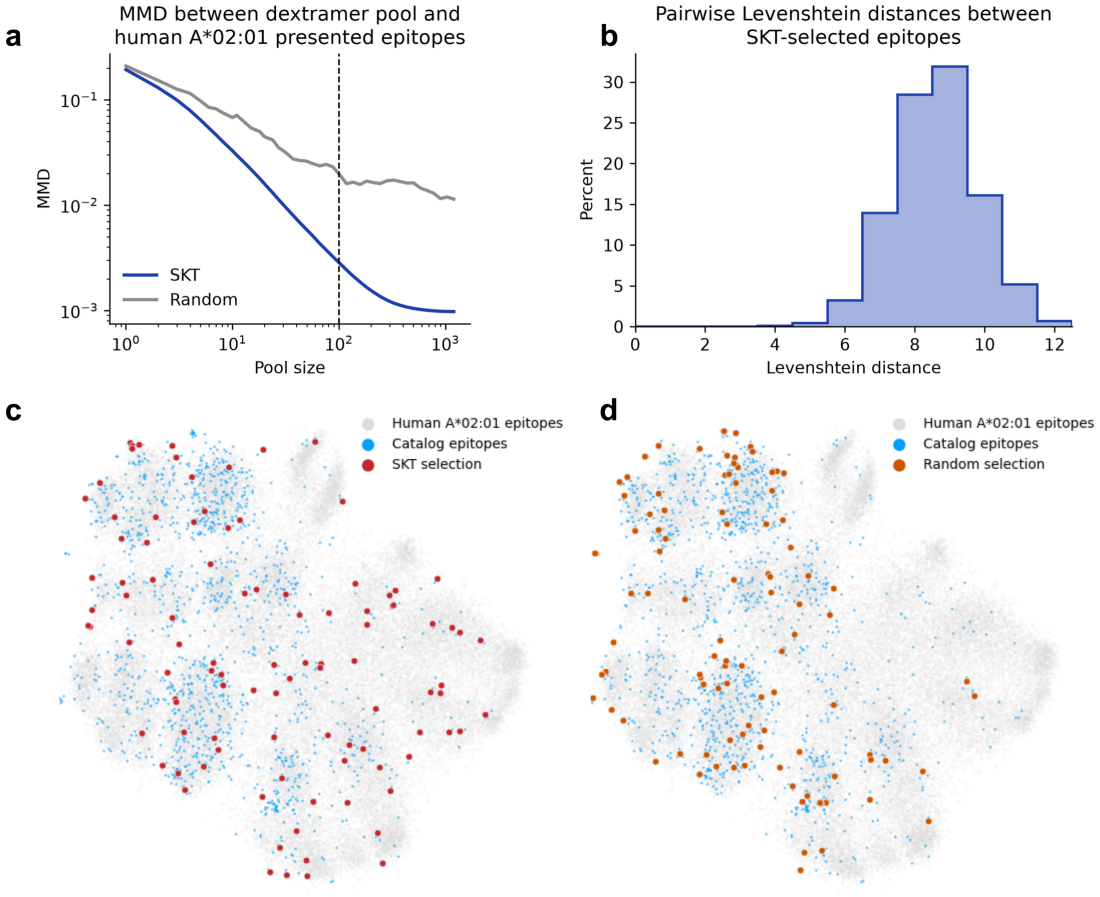
Selecting pHLA targets to minimize distribution shift. a. MMD with Hamming IMQ kernel between dextramers selected by sequence kernel thinning (SKT) and the peptidome, versus i.i.d. random selections from the catalog of manufactured dextramers. We selected a pool size of 100 dextramers, which nearly saturates the information in the catalog by this score. b. Distribution of pairwise Levenshtein edit distances among the selected peptides. c,d. UMAP visualization of the SKT-chosen sequences (c) versus a random set of 100 drawn from the catalog (d).

## B Screening

### B.1 Screens

The synthesized CDRH3 library was assembled into a CAR-scFv expressing backbone through Golden Gate Assembly. Then lentivirus (LV) was produced using library assembly products together with the helper plasmids (Aldevron pALD-Rev-K; pALD-VSV-G-K; pALD-GagPol-K) in HEK293T cells (ATCC CRL-3216). The LV was concentrated using Amicon Ultra - 15 Centrifugal Filter (Millipore Sigma UFC910024) into LV-MAX medium (Gibco A3583401). A HEK293 B2M KO suspension cell line was generated from HEK293 suspension cells (Gibco A35347) by knocking out the B2M gene using SpCas9 (IDT 1081059) and guide RNA (GGCCGAGATGTCTCGCTCCG). We screened the library twice in two different weeks. For each screen 90M HEK293 B2M KO suspension cells were transduced with concentrated LV and cultured for three days. The amount of LV used for transduction was selected as 10 times the amount needed to achieve 30% CAR-scFv expression (Ch2+). After that period, Ch2+ staining of a test population of 1M cells confirmed 55% and 65% CAR-scFv expression respectively in the live cells. Cells were stained with the pool of 100 DNA-barcoded PE-labeled dextramers (dCODE Dextramer, Immudex) according to the manufacturer’s instructions. Right after staining, cells were sorted on a BD FACSAria based on PE signal (dextramer binding). The sorting gate was set to target collection of the 120K cells with the strongest PE signal. We collected 112k and 157k cells from 75.6M and 67.9M live cells respectively.

### B.2 Hits sequencing

Sorted cells were sequenced with single cell RNA sequencing (Chromium Single Cell 5’ Reagent Kits v3 with Feature Barcode technology, 10x Genomics). For each screen, all collected cells were loaded onto a single lane of the Chromium chip. As CDRH3 amplicons including the 10x barcodes were too long for Illumina sequencing, we sequenced them together with the feature barcodes on a PromethION flow cell instead (Oxford Nanopore Technologies).

10x cell barcodes, UMIs, CDRH3 sequences, and dextramer feature barcodes were identified by aligning the flanking sequences (Read1, template switch oligo, framework regions) with parasail.^8^ We selected the reads for which both a valid cell barcode, UMI, and CDRH3 (or cell barcode, UMI, and feature barcode) were present and discarded the rest. Finally, we corrected sequencing errors with an EM-based approach and extracted the UMI counts for each cell-CDRH3 sequence and cell-feature barcode pair. CDRH3 sequences with less than 3 UMIs were assumed to represent PCR artifacts and were discarded.

Given its vector of UMI counts against each target *n_i_*, a droplet was considered to contain a specific binder against target *i* if *n_i_* ≥ 20 and 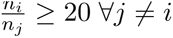.

## C Training

### C.1 LeaVS correction from FACS data

LeaVS^64^ uses a loss term that accounts for variants that were screened but not measured because they did not pass the activity gate. Here we describe how we apply that strategy to train our models.

We only sequence cells *i* whose total dextramer binding events count *y̅_i_* = Σ*_t_ y_it_* over targets *t* is below a sorting gate threshold *y̅_g_*. The objective term for non-sequenced cells is then

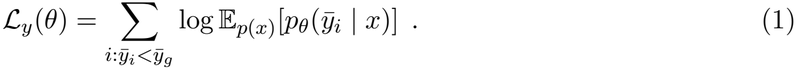

where *p*(*x*) is the distribution of the generative variational synthesis model.

For cells that did not pass the gate we do not have dextramer count data from sequencing. Instead, during sorting, we measure the distribution of the fluorescence signal produced by the dextramers over the entire population. We convert measured fluorescence intensities *v* to estimated total dextramer counts *y̅* with a simple affine mapping

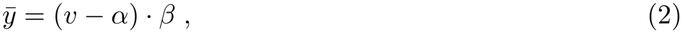

where *α* is the mean background fluorescence estimated from an untransduced control and *β* is a scaling factor estimated by setting *y̅* to geometric mean of the total dextramer counts in the 200 sequenced cells with the strongest signal and *v* to the geometric mean of the fluorescence signal of the 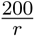 brightest events on the sorter, where *r* is the cell recovery rate, the number of cells recovered during scRNAseq divided by the number of events passing the gate during sorting.

We estimate *y̅_g_* in the same way, and then construct a histogram {(*y̅_b_, h_b_*)} of the estimated dextramer counts with 10 equally spaced bins covering the [0*, y̅_g_*] interval. Using the histogram, we can efficiently approximate the outer sum, obtaining

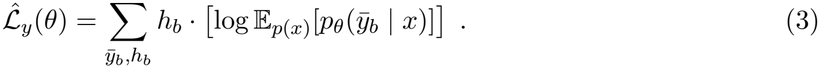

### C.2 Importance sampling approximation

We approximate the expectation over the library distribution *p*(*x*) by Monte Carlo. One approach is to draw samples from *p*(*x*) and score them with *p_θ_*.^64^ However, only a small fraction of the library looks like a hit and so such sequences rarely appear in a minibatch drawn from *p*(*x*), making the gradient estimate noisy. To improve training, we use the importance sampling estimator

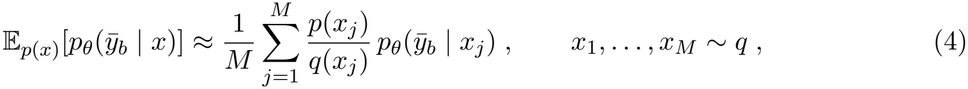

using an exponential family proposal

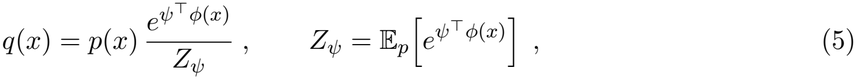

where *ϕ*(*x*) ∈ R^168^ featurizes a sequence by splitting it into 8 regions of approximately equal length and then counting each of the 21 residues (including stop codon) in each of them. *ψ* ∈ R^168^ is a parameter that is periodically updated during training to minimize the variance of the estimator, namely

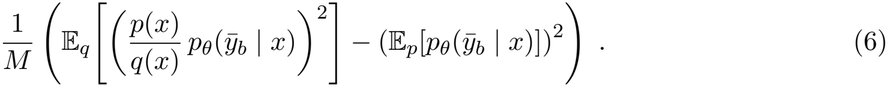

The second term is independent of *ψ*, so it is enough to minimize

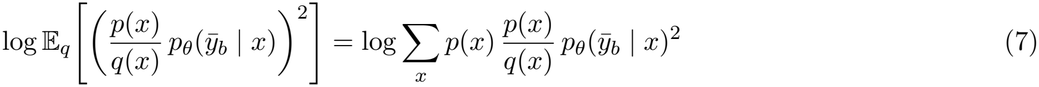

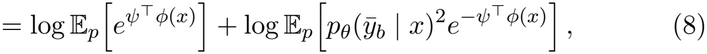

which is convex in *ψ*. In the last step, we used 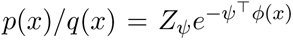, which follows from the definition of the proposal. We approximate each expectation using a buffer of recent samples, weighted by *p*(*x*)*/q*_draw_(*x*), where *q*_draw_ is the proposal that generated the sample.

We sample from *q*(*x*) as follows. When training starts, we draw 90 million samples from *p*(*x*) and precompute *ϕ*(*x*) for each of them. Whenever *ψ* is updated, we cheaply update the weights 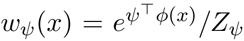. Sampling from *q*(*x*) is then equivalent to sampling from the already drawn library samples using the weights *w*(*x*).

We found that this importance sampling strategy improved performance in practice, as compared to a naive Monte Carlo estimate that just uses samples from *p*(*x*) Figure 13a,b.

### C.3 Scaling laws

To estimate scaling laws, we subsample data within each cross validation fold, and retrain the model from scratch on the smaller dataset. We evaluate the model’s performance on the held-out test set, which is kept fixed as the amount of training data changes, to provide a reliable performance estimate.

An important hyperparameter for scaling is batch size, which affects the noise level of stochastic gradient descent methods. ^18^ Theoretical studies have identified optimal scaling rules for the batch size together with other optimizer hyperparameters.^41;6^ We keep the batch size the same as the training data size changes, but sample each batch from the dataset *with* replacement rather than *without* replacement. This mimics the outcome of optimizer hyperparameter scaling rules, and keeps training computationally efficient even on small datasets, with negligible impact on performance (Figure 13c,d). ^16^

### C.4 Compute usage

All training runs were executed on single NVIDIA A100 GPUs. Median training time was 16m 24s for one cross-validation fold of the full dataset.

**Figure 8:**
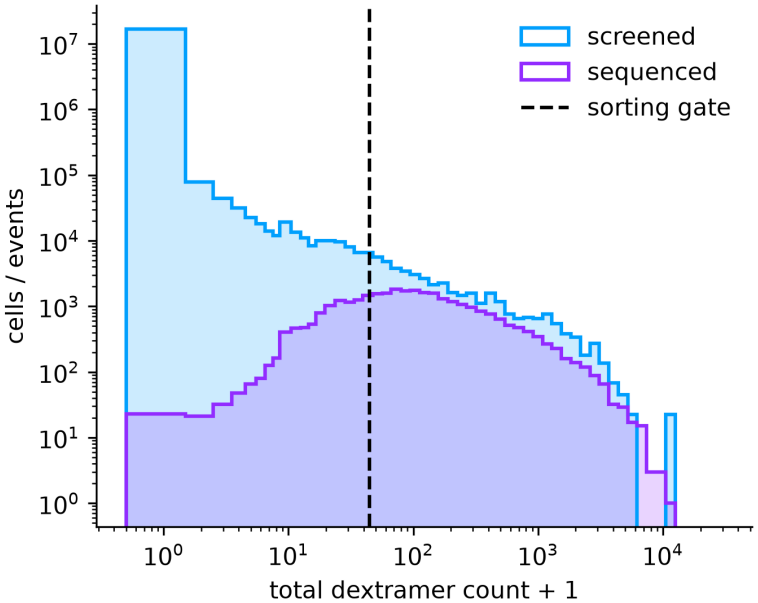
Calibrating FACS to dextramer counts for the LeaVS correction. Distribution of total dextramer counts from sorted and sequenced cells (purple) v.s. the FACS distribution of all cells that passed through the sorted, calibrated to be in terms of dextramer counts (Section C.1).

**Figure 9:**
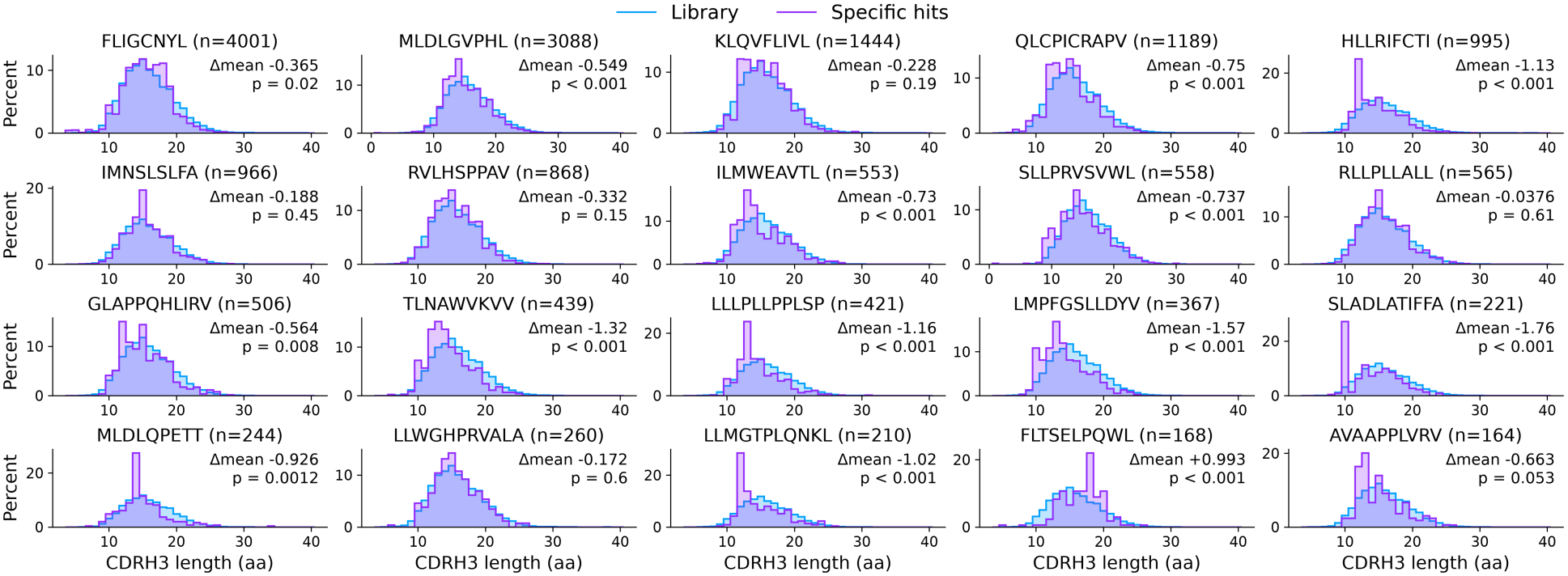
CDRH3 length across specific hits. CDRH3 length of library sequences and specific hits, one panel per pHLA target (*n*, number of specific hits); text, difference in means (specific hits — library) and p-value.

**Figure 10:**
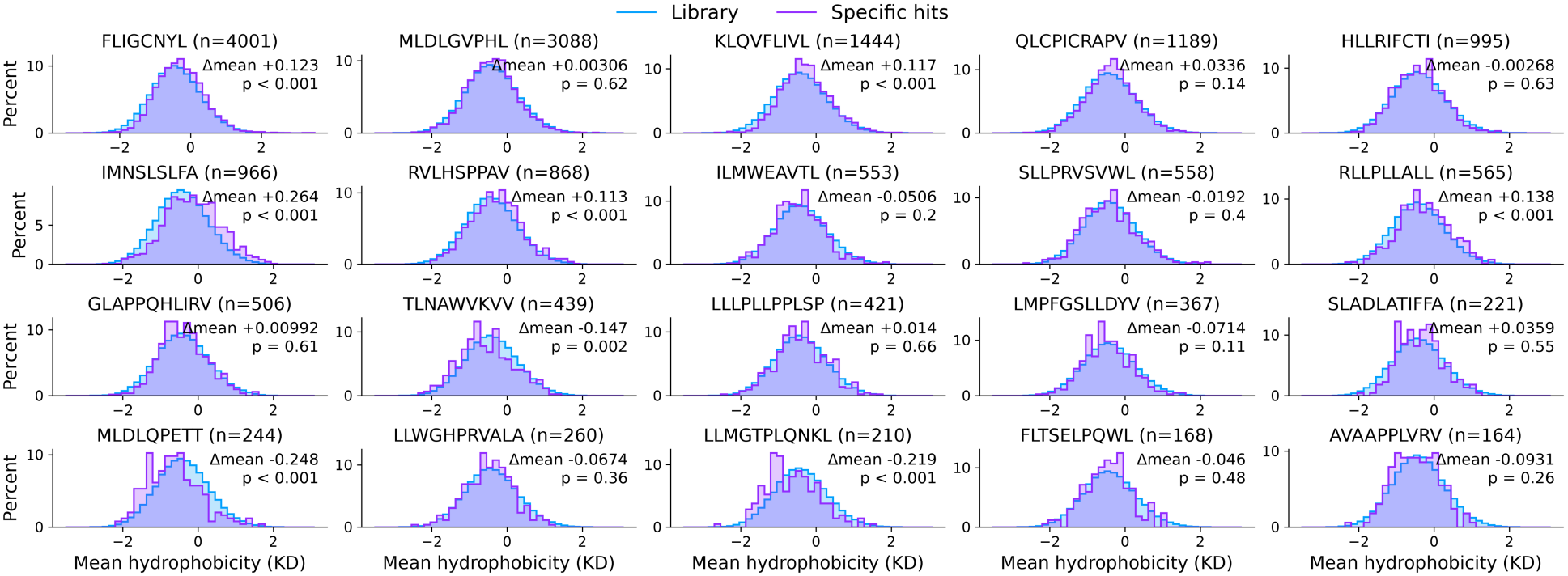
Hydrophobicity across specific hits. Mean hydrophobicity (Kyte–Doolittle) of library sequences and specific hits, one panel per pHLA target (*n*, number of specific hits); text, difference in means (hits − library) and p-value.

**Figure 11:**
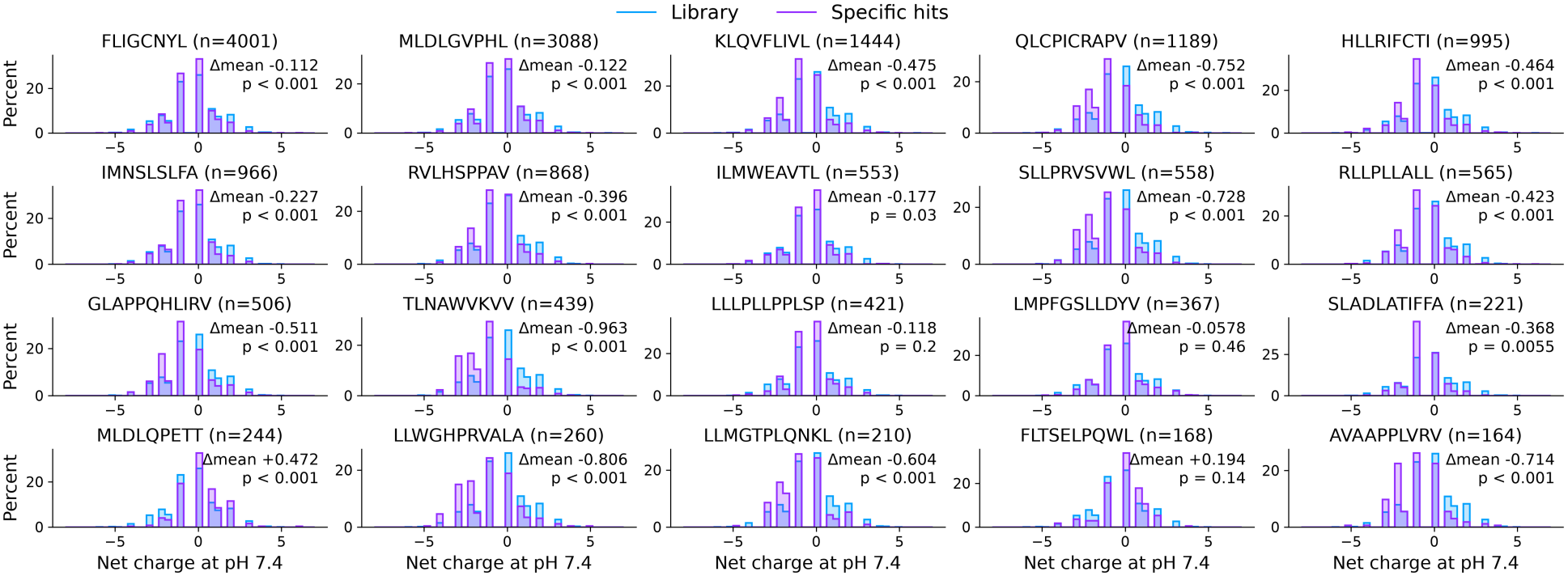
Charge across specific hits. Net side-chain charge at pH 7.4 of library sequences and specific hits, one panel per pHLA target (*n*, number of specific hits); text, difference in means (hits − library) and p-value.

**Figure 12:**
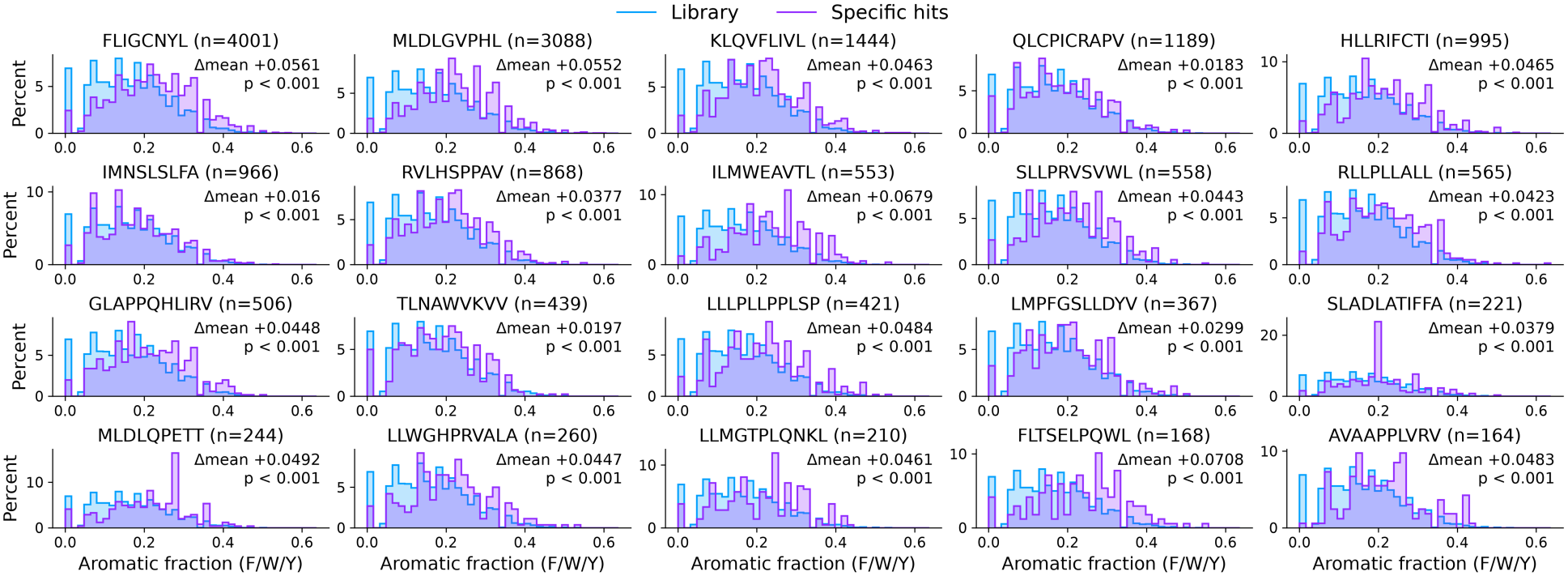
Aromatic residues across specific hits. Aromatic residue fraction (F/W/Y) of library sequences and specific hits, one panel per pHLA target (*n*, number of specific hits); text, difference in means (hits − library) and p-value.

**Figure 13:**
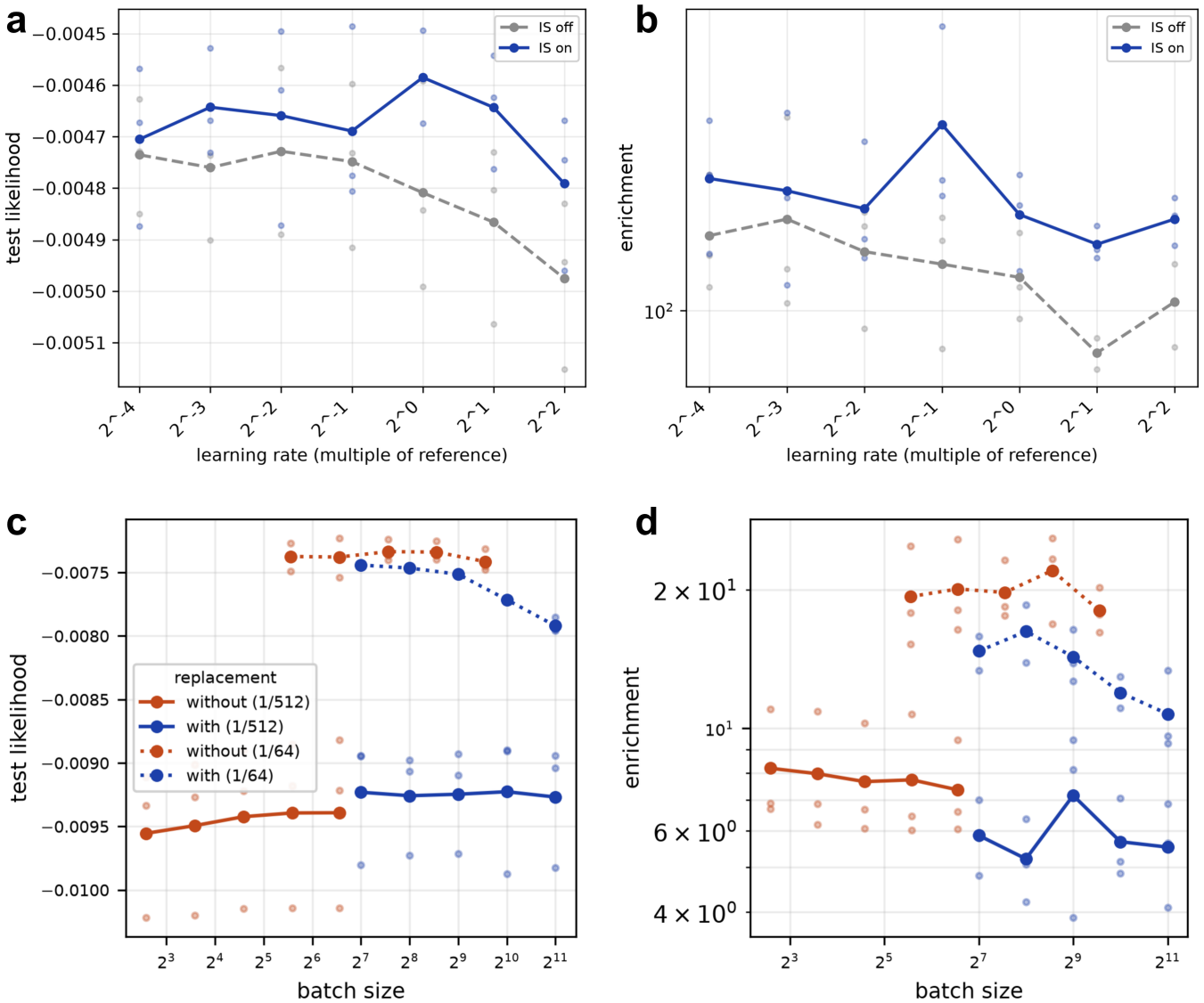
Data scaling’s dependence on the sampling strategy. **a,b.** Importance sampling (IS on) measurably improves test likelihood and enrichment. **c,d** Sampling with replacement allows training models with larger batch sizes, compared to sapling without replacement. This holds across multiple dataset sizes (1/64-th of the full dataset and 1/512-th). Transparent dots show three random seeds, lines show the average.

**Figure 14:**
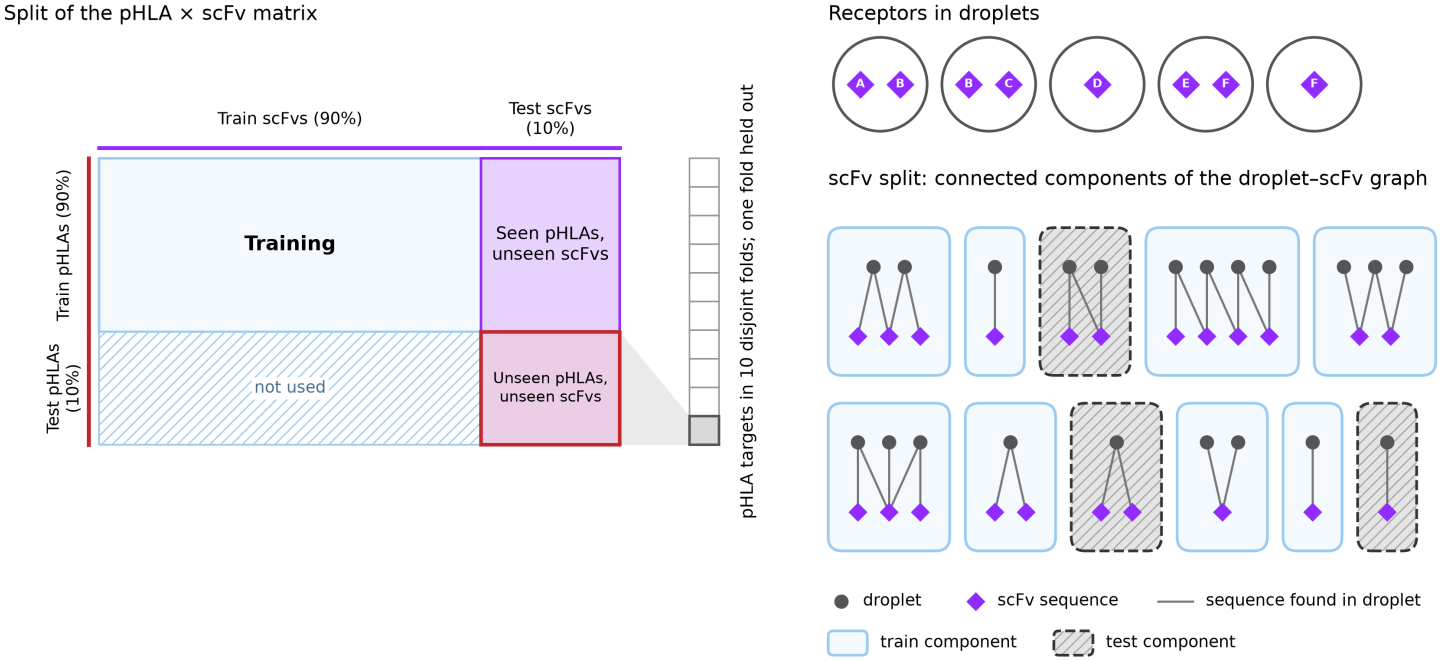
Data splits for training and testing. Left: Split of the pHLA × scFv matrix into training, test and unused blocks; the pHLA targets are divided into 10 folds, one of which is held out to evaluate generalization to unseen pHLAs. Right: scFv sequences are split to avoid sequence overlap. In particular, we grouped droplets into connected components based on whether they shared an scFv sequence, and then required that each connected component was assigned together to train or test.

**Figure 15:**
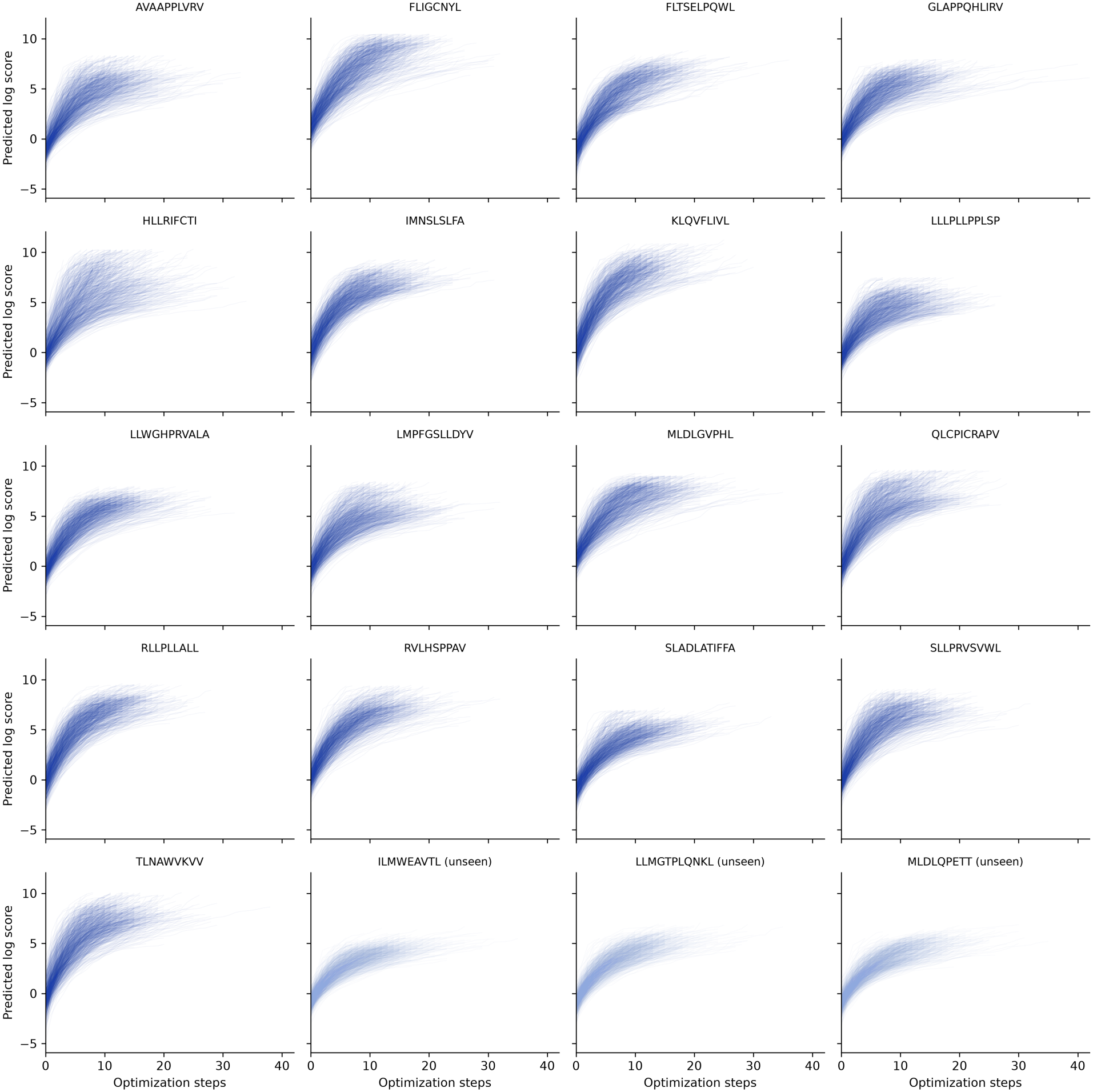
*In silico* optimization trajectories. Predicted log expected dextramer counts (log score) along greedy optimization trajectories, 1,000 per pHLA target, for 20 evaluated targets. The last three panels show pHLA targets unseen during training.

**Figure 16:**
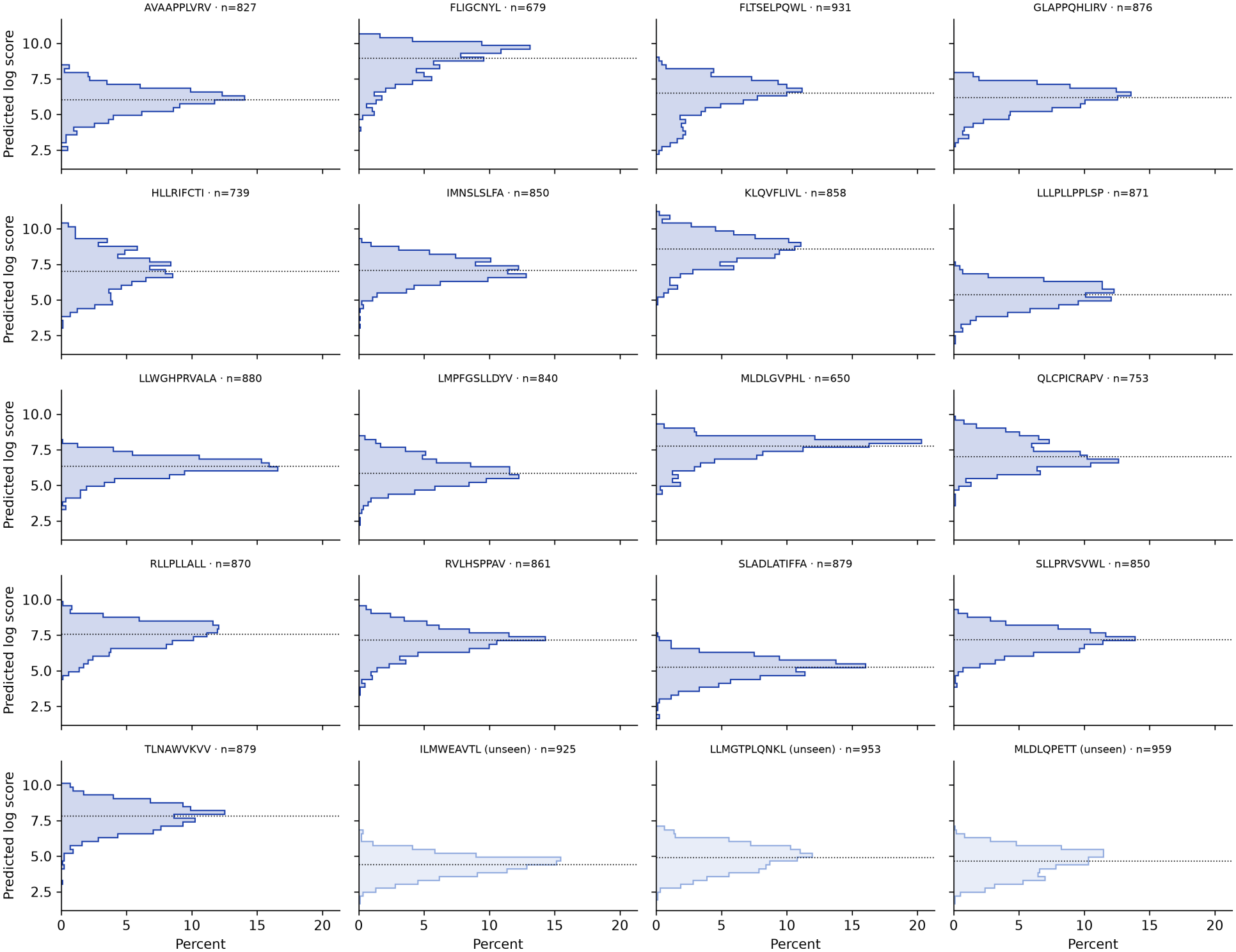
Peaks of the local optima found by *in silico* optimization. Distribution of predicted log scores at the local optima for 20 evaluated pHLA targets, across 1,000 optimization trajectories. The dotted line is the median. The last three panels are pHLA targets unseen during training.

**Figure 17:**
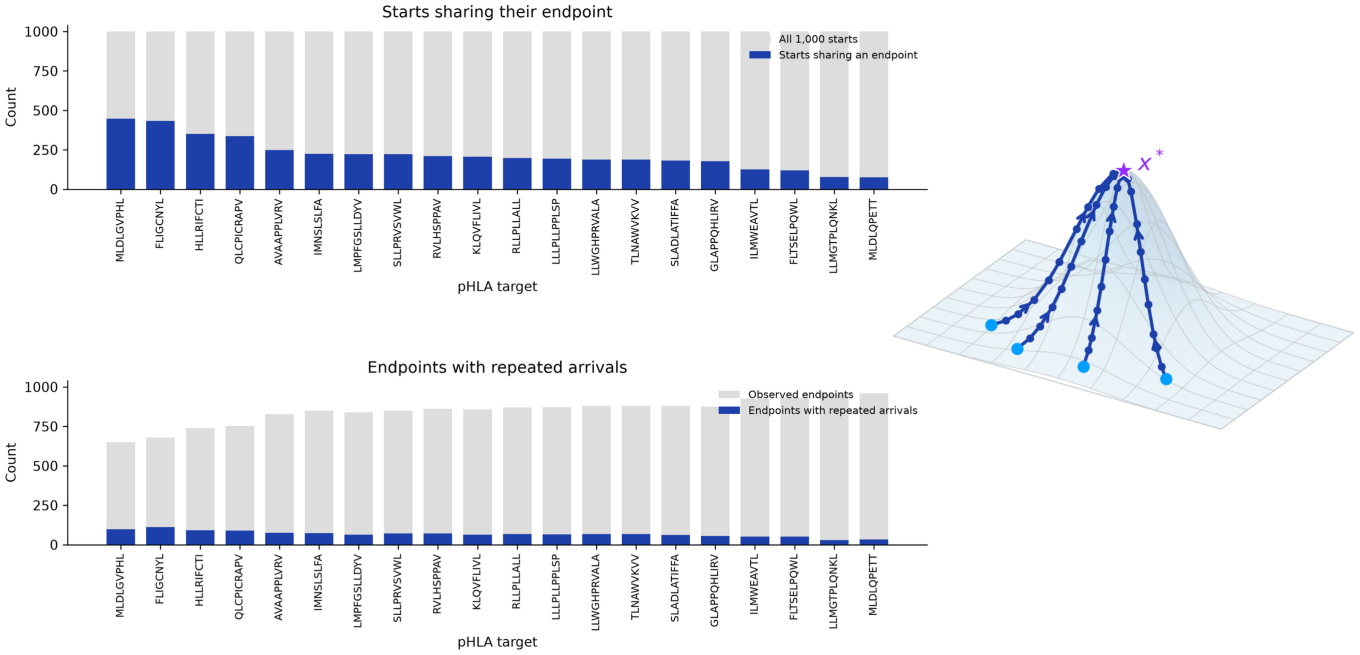
Diversity of local optima. Greedy *in silico* optimization trajectories rarely end up in the same local optimum. We ran 1,000 optimization trajectories starting from random sequences from the library distribution. Top: how often trajectories end up at the same local optimum, across 20 evaluated pHLA targets. Bottom: how often each local optimum is reached by multiple trajectories, across 20 evaluated pHLA targets.

**Figure 18:**
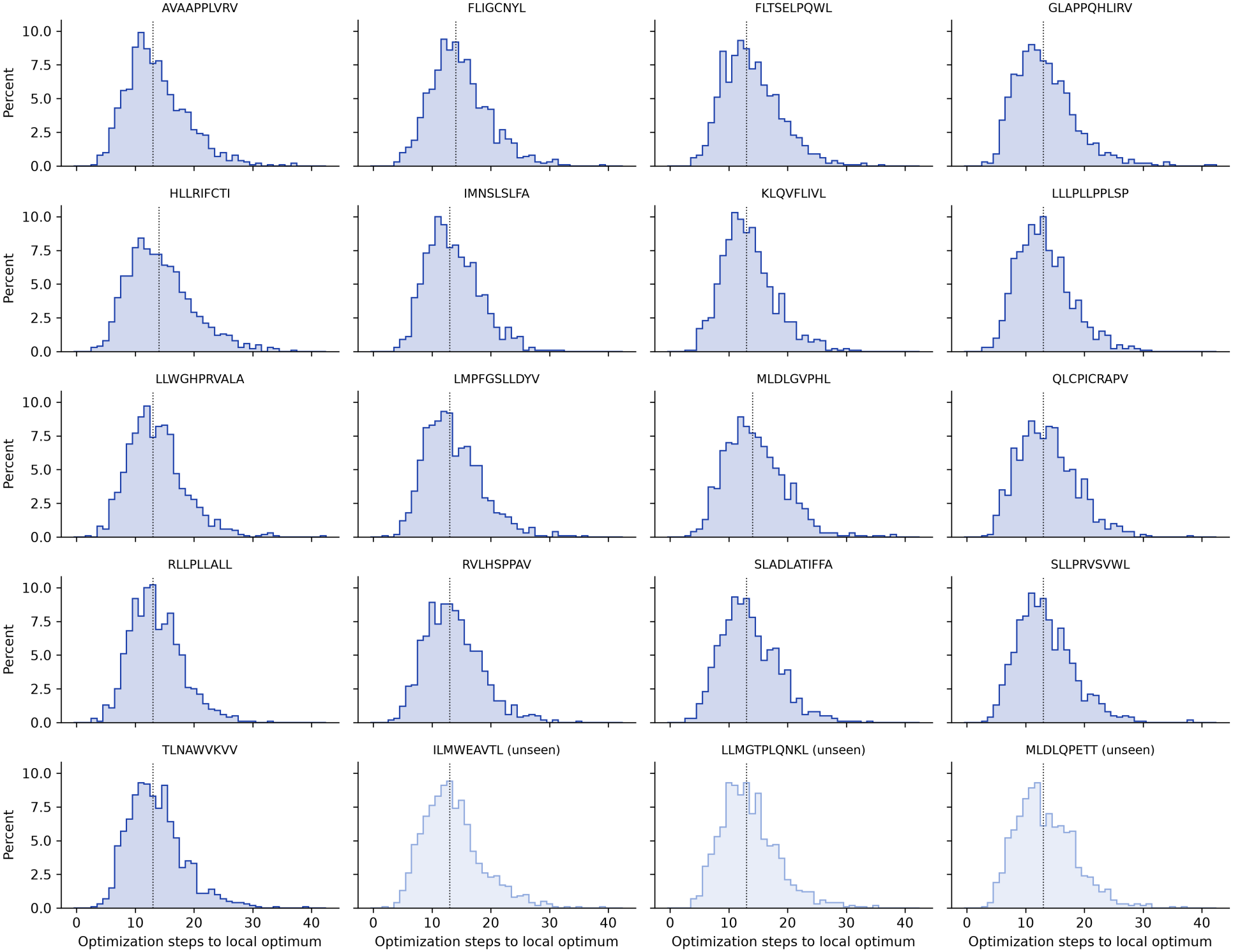
Size of the attraction basins found by *in silico* optimization. Distribution of the number of greedy optimization steps to reach a local optimum for 20 evaluated pHLA targets, across 1,000 optimization trajectories; dotted line is the median. The last three panels are pHLA targets unseen during training.

**Figure 19:**
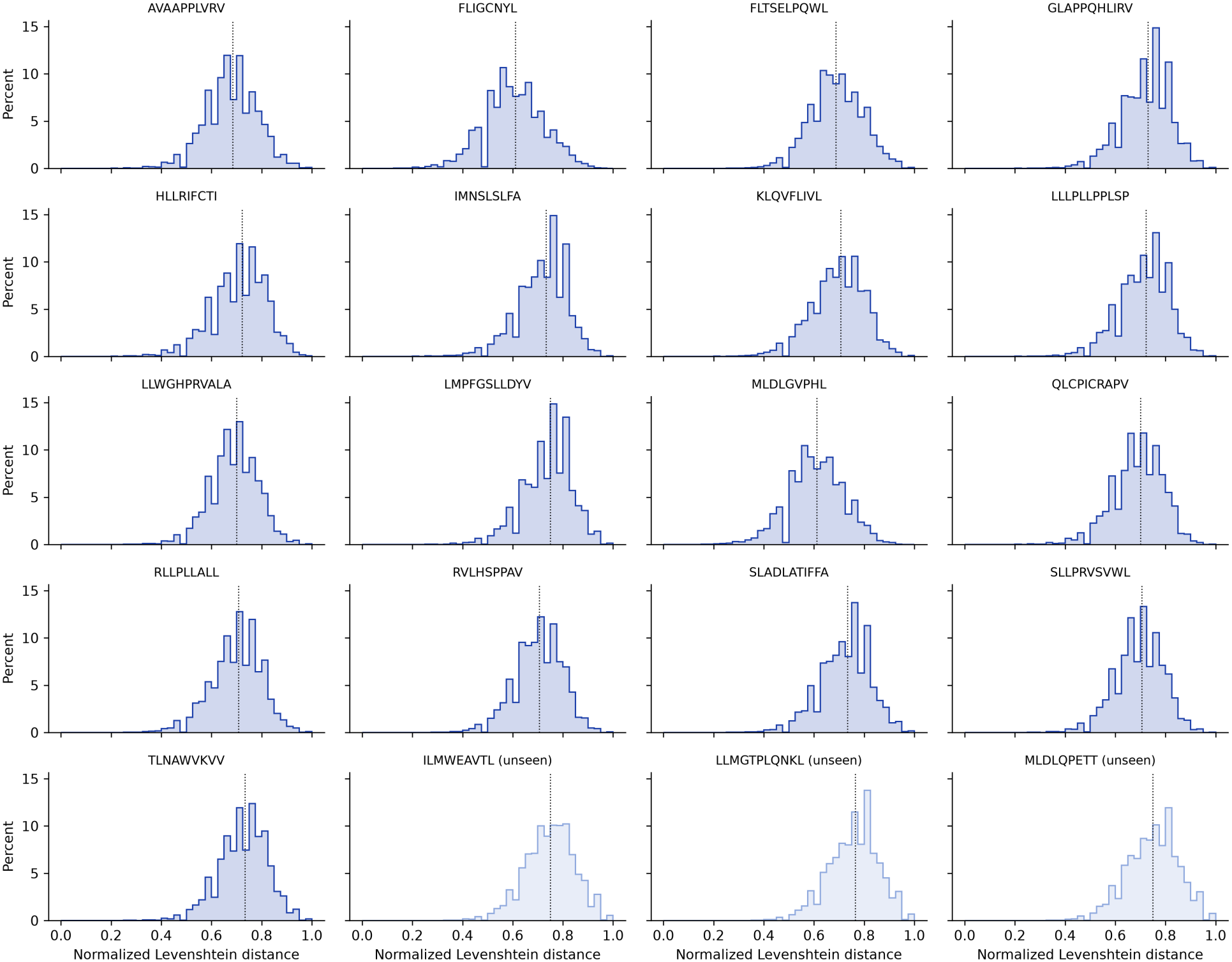
Distances between local optima. Normalized Levenshtein distance between pairs of local optima found by *in silico optimization* for 20 evaluated pHLA targets, across 1,000 optimization trajectories; dotted line shows the median. The last three panels are pHLA targets unseen during training.

**Figure 20:**
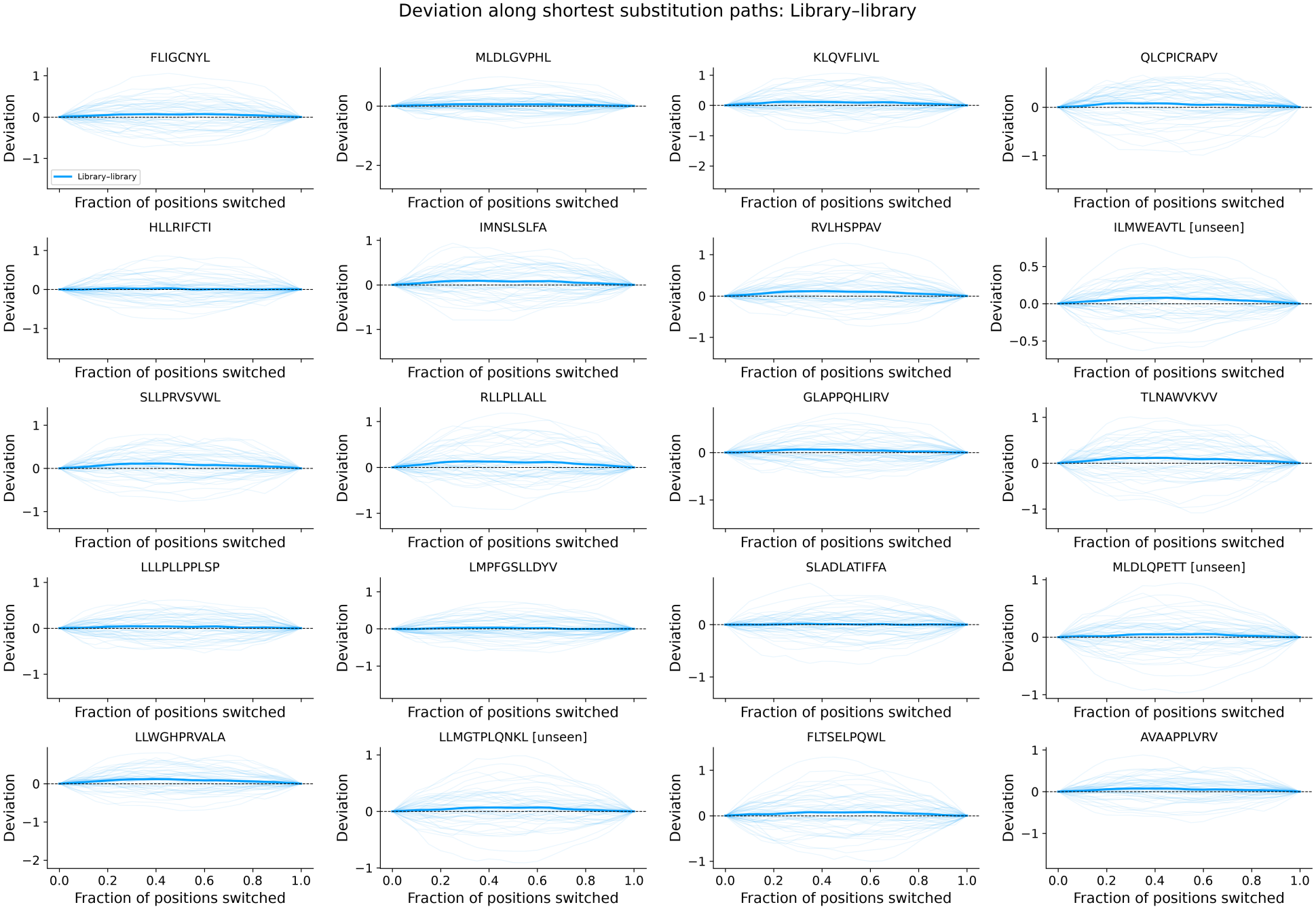
Deviations from convexity in mutational paths between library sequences. Predicted score minus the endpoint chord along shortest substitution paths between library sequences, for 20 evaluated pHLA targets; thin lines, individual paths; thick line, mean.

**Figure 21:**
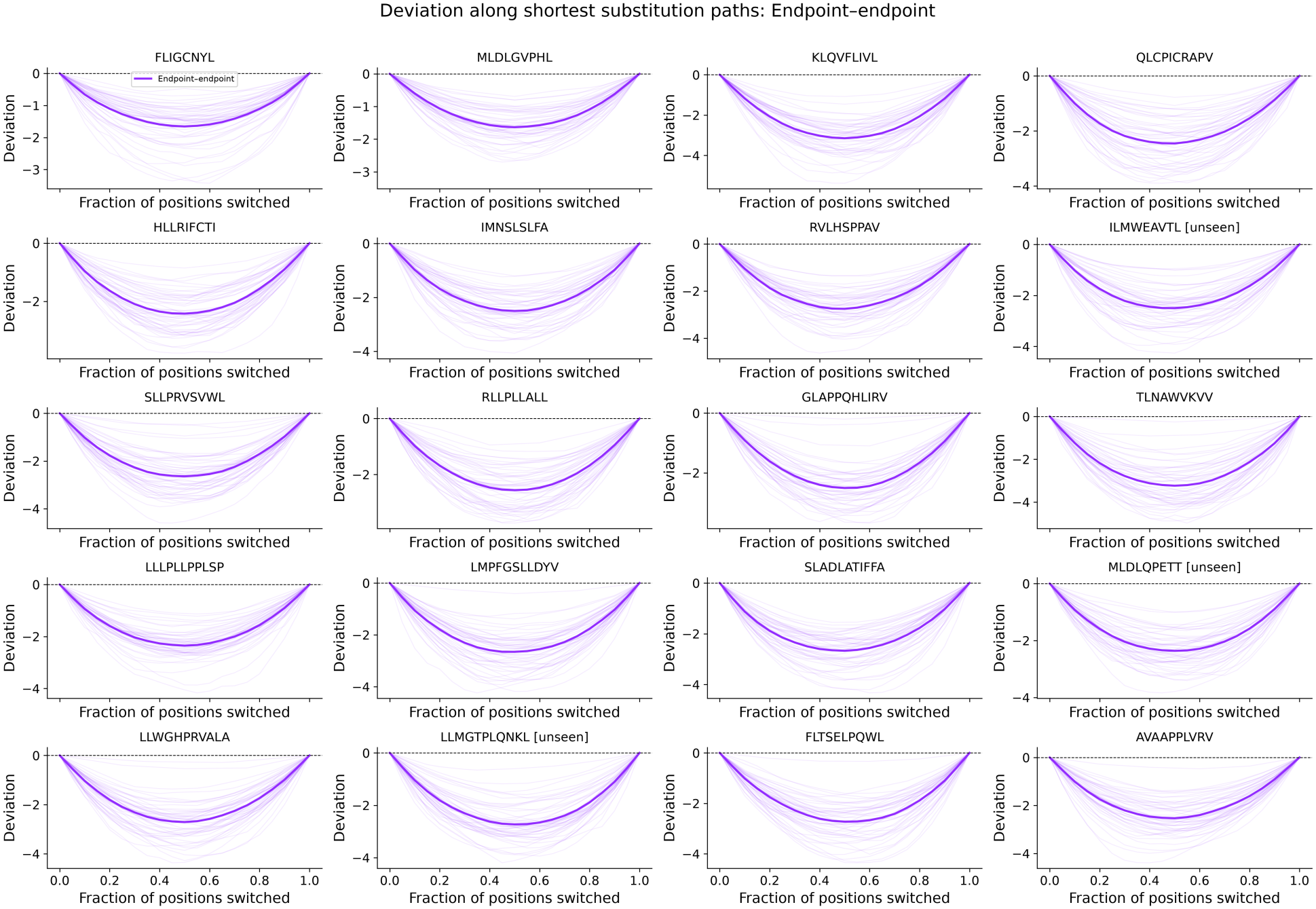
Deviations from convexity in mutational paths between optimum sequences. Predicted score minus the endpoint chord along shortest substitution paths between local optima found by greedy optimization, for 20 evaluated pHLA targets; thin lines, individual paths; thick line, mean.

**Figure 22:**
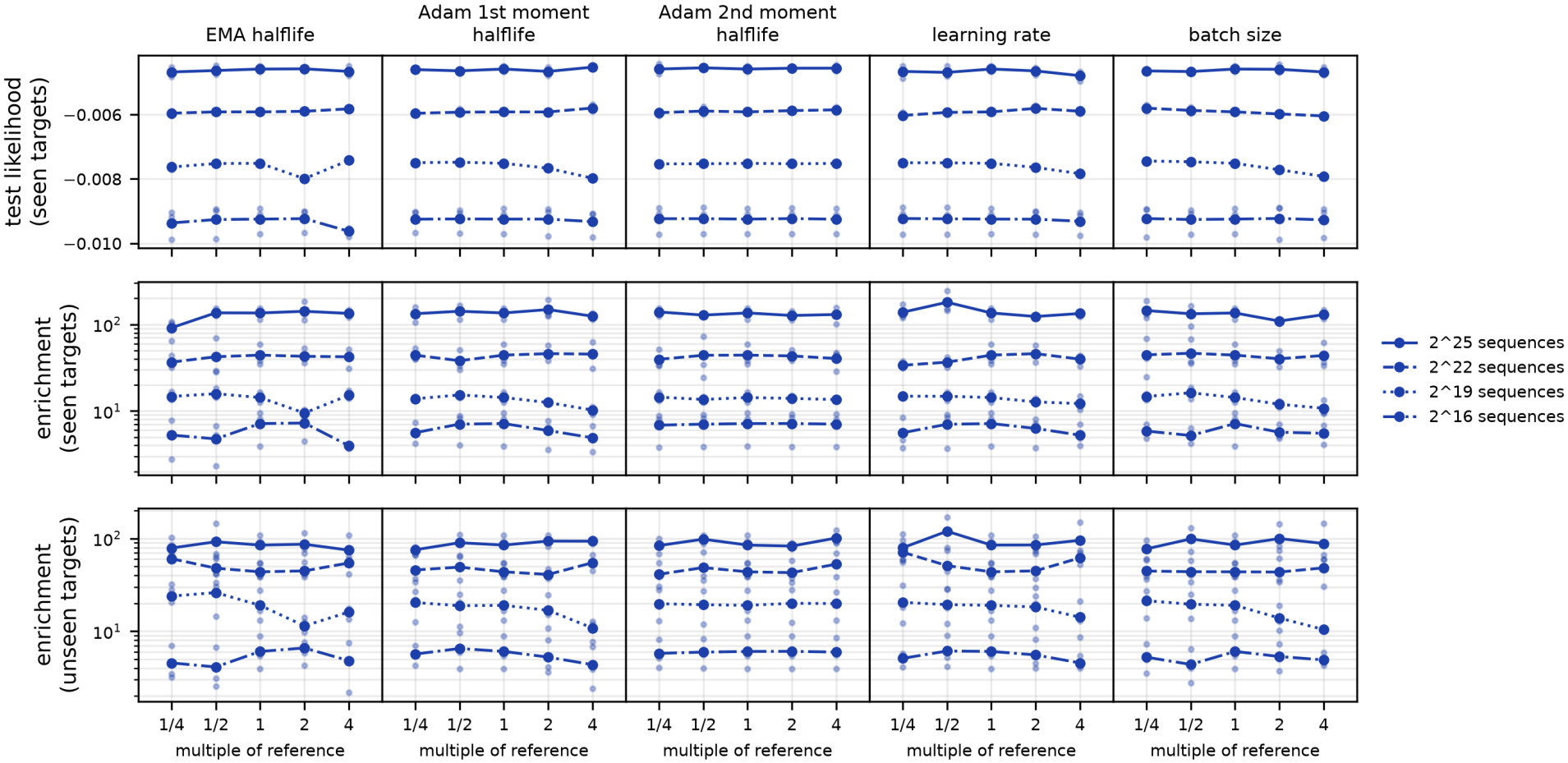
Model performance is insensitive to training hyperparameters. Hyperparameter values are given as a multiple of the reference value used for the scaling law. For the batch size and learning rate, we scale the other hyperparameters according to relationships given by scaling rules for adaptive gradient algorithms ^41;6^

**Figure 23:**
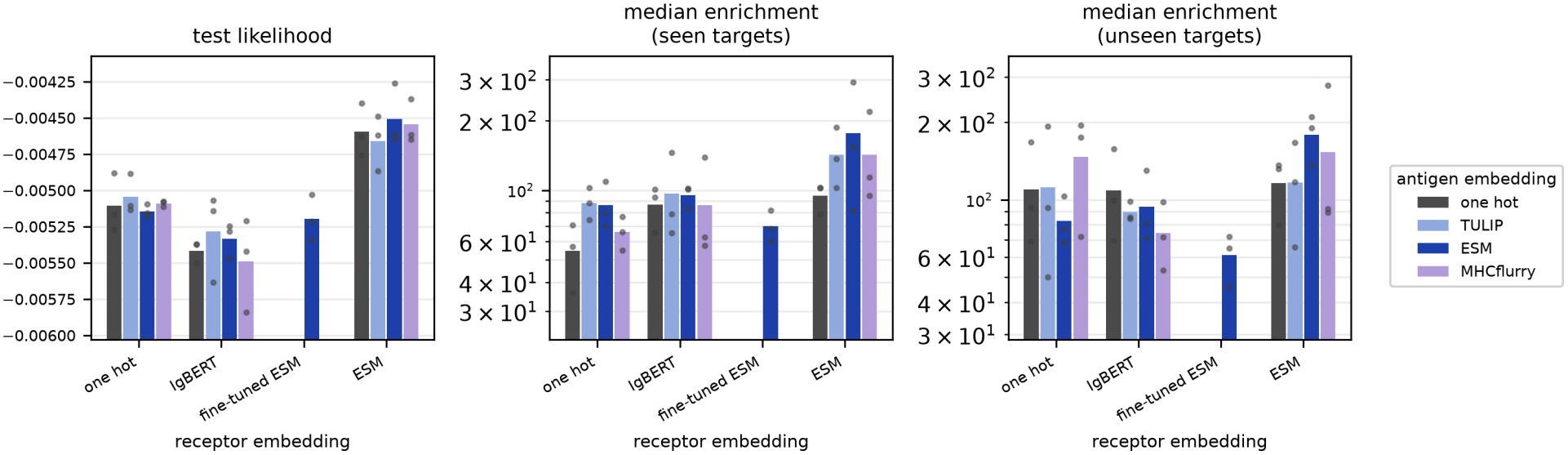
Performance with fine-tuned ESM. We also compared our model to fine-tuned ESM, where instead using fixed encodings from pre-trained ESM, we backpropagated through the model. Performance decreases. Transparent dots show different random seeds, bars show the average.

**Figure 24:**
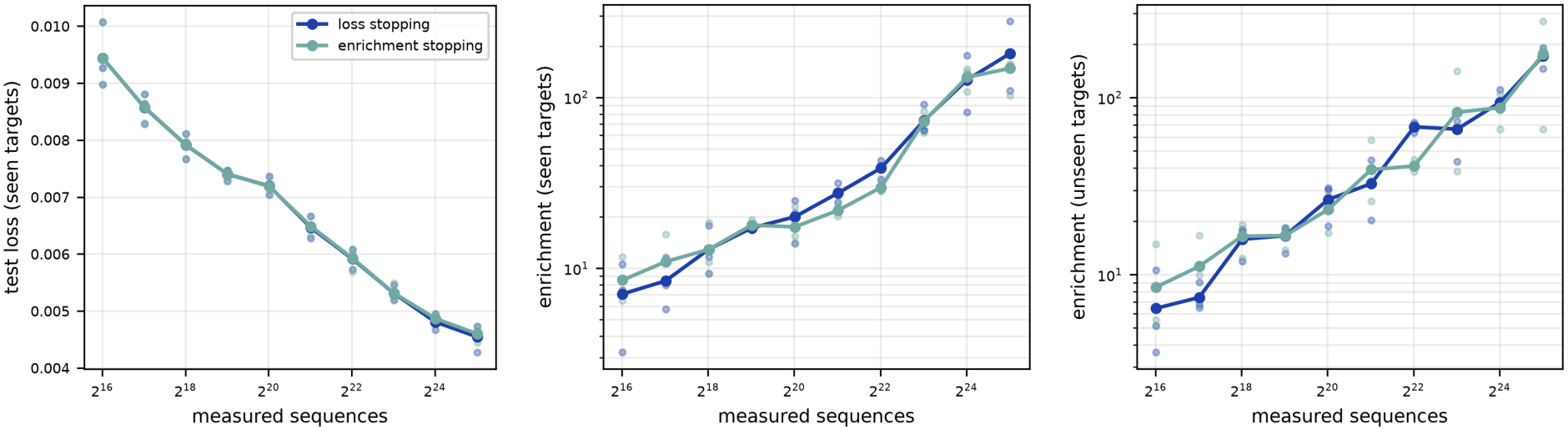
Data scaling’s dependence on early stopping metric. Stopping based on the validation set loss or the validation set enrichment score. (a) Test loss. (b) Enrichment (increase in precision at recall at least 0.2) for pHLA targets that appear in the test set. (c) Enrichment for unseen targets. Transparent dots show three random seeds, lines show the average.

**Figure 25:**
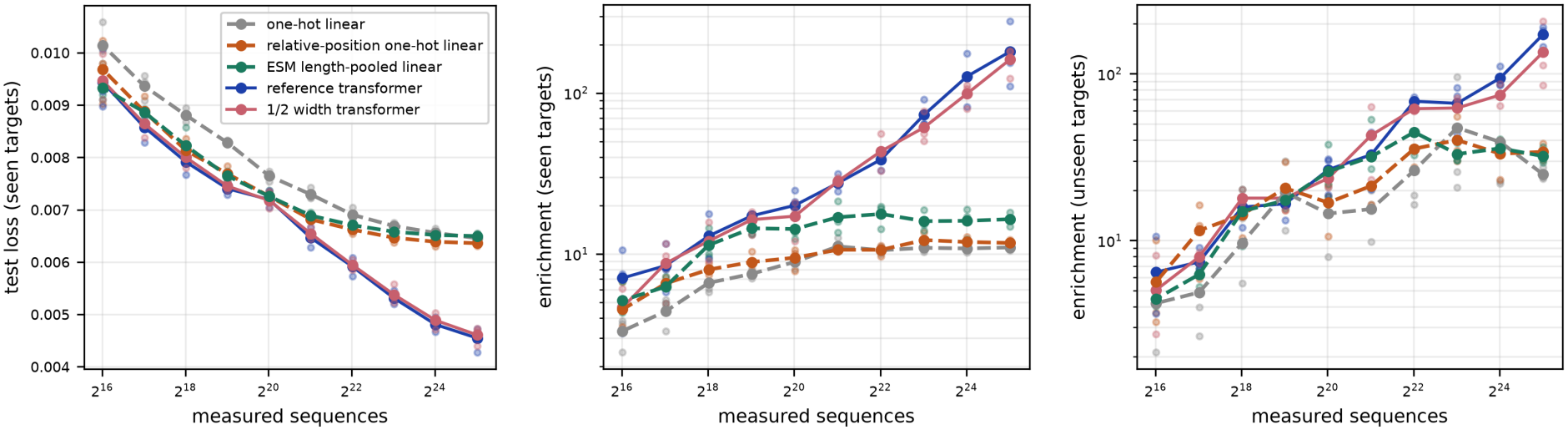
Scaling’s dependence on model size. (a) Test loss. (b) Enrichment (increase in precision at recall at least 0.2) for pHLA targets that appear in the test set. (c) Enrichment for unseen targets. We consider three linear models, using one-hot sequence encodings, one-hot with position encodings, and ESM sequence embeddings pooled across the length. We compare to the transformer size used in the scaling laws (reference) and a model with half the width, scaled by *µ*P. Transparent dots show three random seeds, lines show the average.

